# Effect-field geometry reveals a shared mathematical architecture for biological emergence across scales

**DOI:** 10.64898/2026.12.13.773623

**Authors:** Nina Hanbing Zhang, Yang Luo, Shuohan Liu, Yufei Jiang, Mingyue Deng, Yansheng Kan, Jiliang Hu, Xi Chen, Zhen Zhou, Chen-Yu Zhang

## Abstract

Modern biology can identify the genes, pathways, cell states and cell types associated with physiological and pathological transitions, yet it lacks a general quantitative object for explaining how local biological actions become organized into higher-level states. Here we introduce and operationalize a recursive hierarchy of biological emergence that extends from molecular regulation to cellular states, tissue-organ function, organismal homeostasis, population and intergenerational dynamics, and species-environment organization. To render this hierarchy empirically testable, we organize biological components and states on empirical manifolds, represent their regulatory or functional actions as effect fields, and use relaxational dynamics to determine whether emergence occurs-defined here as stable collective organization beyond null expectations together with the acquisition of coherent higher-level function. We then develop effect-field geometry to expose the relational organization through which emergence arises, how biological actions vary, are transported, mix and reorganize, and to recast biologically distinct emergence processes as comparable quantitative structures. From the angular and spectral relations that recur across levels, we further distil a candidate H4-derived mathematical representation of higher-order effect-field organization.

At the molecular level, miRNA regulation developed structural and functional collective organization on a pan-cancer gene manifold. At the cellular-state level, multichannel cancerization traversed a shared lateral-reorganization corridor before diverging into cancer-specific malignant branches. Applying the same geometric representation at the tissue-organ level characterized ageing as a burden-service displacement accompanied by organ-specific reorganization, whereas small-extracellular-vesicle intervention produced distinct, service-preserving recovery branches rather than a uniform return to the young state.

Effect-field geometry thus offers a candidate general architecture for converting emergence processes with different biological substrates, variables and scales into quantitative, comparable relational objects. It enables cross-system and cross-level analysis without requiring shared components or mechanisms, and suggests that an intervention can be evaluated not only by the components it alters, but also by whether it has redirected the organized state of the system.

## Main

Modern biology has become increasingly capable of resolving the components and states associated with physiological and pathological transitions^1^, from molecular interactions to tissue organization. The prevailing explanatory strategy is to use altered genes, pathways, cell states or cell types to account for whole-system phenotypes^2,3^. This component-centred paradigm has generated indispensable mechanistic insight, but increasing resolution does not by itself explain how local biological actions become organized into higher-level states. A tumour, an ageing organ or a recovering tissue is not simply a catalogue of altered components^2,4,5^; it is an organized state generated by interactions, constraints and reconfiguration across scales.

Considerable progress has been made in describing biological organization mathematically. Differential and pathway analyses identify altered components and functions^6,7^; statistical models distinguish biological states; manifold, diffusion and trajectory methods recover the arrangement and progression of high-dimensional states^8-10^; and regulatory-circuit and landscape–flux theories describe attractors, stability and non-equilibrium transitions^11-13^. Together, these approaches characterize composition, state-space structure and dynamics, but do not provide a common representation for comparing biological action across organizational levels.

Emergence provides a natural theoretical context for this missing layer. Its quantitative value in physics and complex-systems research is not merely the assertion that the whole exceeds the sum of its parts, but the construction of effective variables—such as order parameters, collective modes, fields and coarse-grained coordinates—that connect local interactions to macroscopic states^14-16^. These variables are neither isolated components nor final phenotypes; they describe how components become collectively organized. Extending this logic to living systems is difficult because the relevant effective variables are rarely known in advance. Biological systems combine heterogeneous molecular actions, nested organizational levels, adaptive regulation and non-equilibrium dynamics, usually observed through incomplete high-dimensional measurements^17-19^.

Existing empirical models of emergence often place an action field on an underlying state space and examine its collective dynamics^5,20^. This approach can describe state arrangement, local field values and the formation of domains or attractors, but it does not directly characterize the relational organization of the field itself: how biological actions are compared and transported between neighbouring states^21^, mixed across channels or accumulated as path-dependent residuals. Nor does it establish which aspects of this organization can be compared across molecular, cellular and tissue-organ levels. This leaves a methodological gap between modelling collective dynamics within one system and reconstructing emergence across heterogeneous biological scales.

Here we ask whether the organization of biological action can be reconstructed from high-dimensional data and compared across nested biological levels. Our investigation spans three such levels, from microRNA (miRNA)-mediated regulation at molecular level^22,23^, through multichannel cancerization at the cellular level^24^, to physiological ageing and its modulation by small extracellular vesicle (sEV) at the tissue-organ level^6^. We first examine whether molecular and cellular-state fields develop organization beyond their underlying state manifolds and scalar field values, then compare the resulting structures across levels, and finally test whether the inferred framework can resolve organ-level ageing and intervention-associated recovery.

## Results

### A nested hierarchy generates testable predictions for biological emergence

We organized biological emergence recursively: molecular actions form regulatory programmes; molecular programmes combine to generate cellular states; cellular states and populations generate tissue-organ functions; organ systems generate organismal homeostasis and behaviour; individuals generate population and intergenerational dynamics; and populations, species and their environments generate evolutionary, community and ecosystem-level organization (Fig. 1A).

**Fig. 1.**
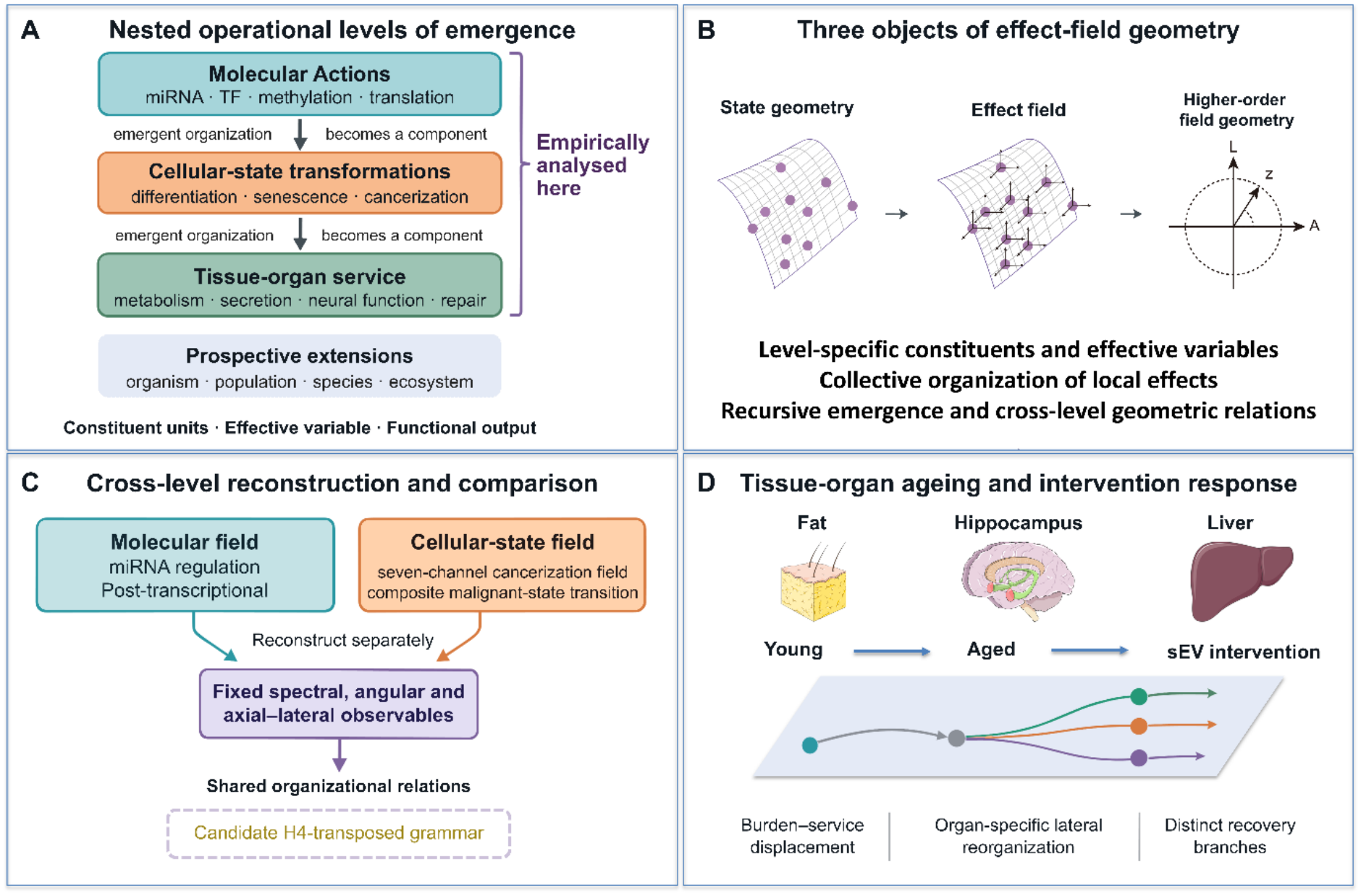
Operational hierarchy and cross-level study design for effect-field geometry. **(A)** Biological emergence is represented as nested operational levels in which emergent organization at one level becomes an effective component at the next. Levels are distinguished by its constituent units, effective variable and functional output. The molecular, cellular-state and tissue-organ levels analysed here are coloured; organismal, population, species and ecosystem domains are shown as proposed future extensions. **(B)** Effect-field geometry distinguishes state geometry, an effect field assigning regulatory or functional actions to states, and higher-order field geometry comprising transport, channel mixing, path-dependent residuals and axial–lateral reorganization. **(C)** Molecular miRNA and seven-channel cellular-state cancerization fields are reconstructed separately and compared using fixed spectral, angular and axial–lateral observables. Shared organizational relations motivate a candidate H4-transposed grammar rather than establish it as a prerequisite of the framework. **(D)** The framework is applied to physiological ageing and sEV intervention in fat, hippocampus and liver, resolving burden–service displacement, organ-specific lateral reorganization and distinct recovery branches.

In this hierarchy, the collective organization emerging at one level becomes an effective component at the next. A miRNA repertoire, for example, emerges from individual miRNA actions but subsequently becomes one regulatory channel within a cellular-state transition. A biological level is therefore distinguished changes in its constituent unit, effective variable and functional output.

This recursive view generated our working hypothesis: emergence should become empirically detectable when local biological actions acquire an organization not reducible to individual component values or state arrangement alone. It further predicts that a programme emerging at one level can participate as a component at the next, while distinct levels may retain comparable higher-order relations despite differences in their biological substrate (Fig. 1B).

We examined these predictions at the first three levels of the hierarchy, using miRNA regulation as a molecular entry point, multichannel cancerization as a cellular-state transition and physiological ageing with sEV intervention as a tissue-organ process. Operationally, we asked whether local actions acquired relational field organization within each level, whether an emergent molecular programme became an organized channel within the higher-order cellular-state field, and whether comparable organization extended to organ-level decline and recovery (Fig. 1C, D).

### miRNA regulation forms a gauge-like field on a Riemannian pan-cancer gene base

We first examined emergence at the molecular level using miRNA regulation (Fig. 2A). We constructed a miRNA effect field on a gene manifold derived from mRNA expression in normal tissue adjacent to tumour (NAT) and tumour samples across eight cancer types: non-small-cell lung cancer (NSCLC), breast cancer (BC), colorectal cancer (CRC), clear-cell renal cell carcinoma (CCRCC), glioblastoma (GBM), head and neck squamous cell carcinoma (HNSCC), pancreatic ductal adenocarcinoma (PDA), and uterine corpus endometrial carcinoma (UCEC). In the fused NAT–tumour transcriptomic space, scanning Gaussian-affinity k-nearest-neighbour (KNN) graphs identified a stable connected base at *τ*= 0.23, yielding a largest connected component (LCC) of 11,990 genes that captured 97% of connected genes and occupied 95% of the graph, with a mean degree of 48.22 (Fig. 2B, C; Supplementary Fig. 1A–C).

**Fig. 2.**
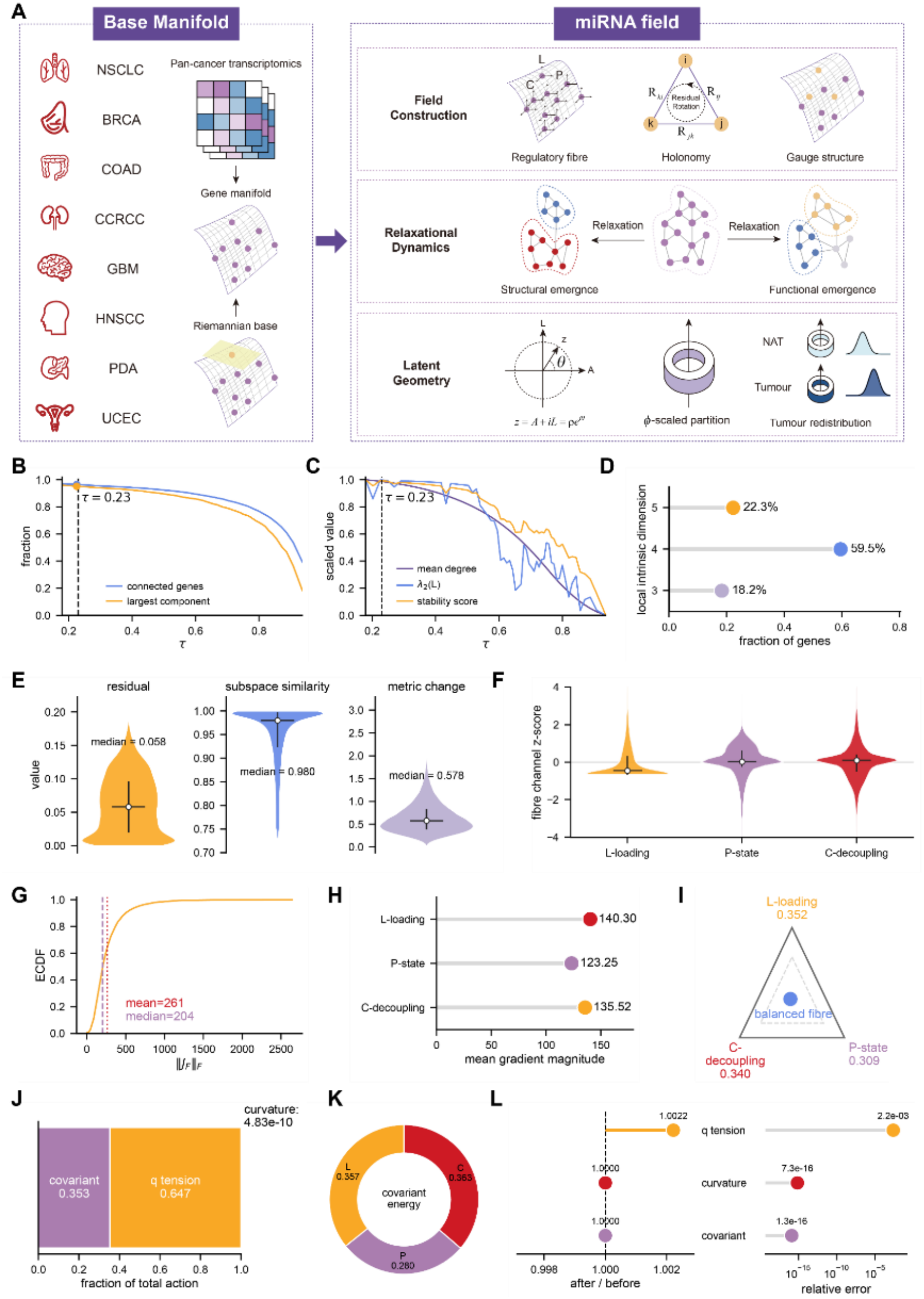
miRNA regulation forms a gauge-like field on a Riemannian pan-cancer gene base. **(A)** Overview of the framework. Pan-cancer transcriptomes from normal adjacent-to-tumour tissue (NAT) and tumour samples across eight cancer types define a gene-state base manifold on which miRNA regulation is represented by a three-component fibre comprising latent miRNA loading (L), protein-linked repression state (P) and RNA–protein decoupling (C). **(B)** Fractions of connected genes and genes retained in the largest connected component across neighbourhood scale *τ*. **(C)** Mean degree, algebraic connectivity *λ*_2_(*L*) and stability score across *τ*. **(D)** Distribution of local intrinsic dimensionality. **(E)** Local reconstruction residual, tangent-subspace similarity and metric change; annotations indicate medians. **(F)** Distributions of standardized L-, P- and C-channel states. **(G)** Empirical cumulative distribution of the fibre-Jacobian magnitude, ∥ *J*_*f*_ ∥_*F*_; dashed lines indicate mean and median. **(H)** Mean gradient magnitude of each fibre channel. **(I)** Relative L, P and C contribution to the regulatory fibre. **(J)** Decomposition of total action into covariant mismatch and fixed biological readout (q) tension; curvature is indicated separately. **(K)** Covariant-energy partition among L, P and C. **(L)** Orthogonal fibre-basis rotation test showing after/before ratios and relative errors for *q* tension, curvature and covariant energy. NSCLC, non-small-cell lung cancer; BC, breast cancer; Colon (CRC), colorectal cancer; CCRCC, clear-cell renal cell carcinoma; GBM, glioblastoma; HNSCC, head-and-neck squamous-cell carcinoma; PDA, pancreatic ductal adenocarcinoma; UCEC, uterine corpus endometrial carcinoma.

The resulting graph displayed local properties consistent with a Riemannian-like gene-state manifold. Local coordinate patches were effectively four-dimensional, with a median reconstruction residual of 0.058. Adjacent tangent patches were strongly compatible, with a median principal angle of 7.35° and a median subspace similarity of 0.980, and the local metric proxy remained non-degenerate, with a median condition number of 3.59 (Fig. 2D, E; Supplementary Fig. 1D–I). The base was also loop-resolved, containing 491,742 edges, 479,753 independent cycles and only 83 leaves. Thus, the miRNA field was placed on a stable, locally low-dimensional and cycle-rich gene-state base.

With the base geometry defined, miRNA regulation was represented at each gene by a three-component fibre state comprising latent miRNA loading (L), protein-linked repression state (P) and RNA–protein decoupling (C) (Fig. 2A, F). The miRNA fibre changed strongly across the manifold, with a mean fibre-Jacobian Frobenius norm of 260.74 and a median of 203.78 (Fig. 2G). This variation was distributed across all three fibre channels: mean gradient norms were 140.30, 123.25 and 135.52 for L, P and C, respectively (Fig. 2H). The miRNA field therefore occupied a balanced three-dimensional regulatory fibre (Fig. 2I).

Triangular holonomy resolved the local algebra of the miRNA field. After removing the identity component of each loop transport, residual holonomy was almost entirely skew-symmetric. Across 100,000 sampled triangles, the skew component accounted for a mean fraction of 0.9785 of the total Frobenius norm. The residual magnitude was small, with mean and median skew norms of 5.77 × 10^−4^ and 5.11 × 10^−4^, respectively (Supplementary Fig. 1J–L). Loop transport therefore generated weak infinitesimal rotation on the L–P–C fibre.

The rotational residuals were organized within a three-dimensional channel-mixing space. The empirical residuals were captured by three modes, accounting for 41.1%, 32.8% and 26.2% of the variance, and were reconstructed to machine precision using the canonical L–P, L–C and P–C skew generators (Supplementary Fig. 1M, N). These generators formed a closed 𝔰𝔬(3) algebra (Supplementary Fig. 1O), identifying rotational mixing among the three fibre channels as the dominant structure of triangular holonomy in the miRNA field.

Action decomposition placed this connection in a weak-curvature regime. Across 319,896 triangular loops, total curvature energy was 0.1523, representing 4.83 × 10^−10^ of the unit-weighted total action (Fig. 2J). Under the unit-weighted convention, covariant mismatch and fixed biological readout tension contributed 35.3% and 64.7% of the total action, respectively. Within the covariant sector, L-loading, protein state and RNA–protein decoupling contributed 35.7%, 28.0% and 36.3% of covariant energy (Fig. 2K). Node-level action was strongly localized: the top 1%, 5% and 20% of genes captured 23.9%, 54.2% and 79.1% of total node energy, respectively (Supplementary Fig. 1P, Q). The regulatory load of the miRNA field was therefore carried by localized covariant stress and fixed readout tension on an almost-flat connection. Orthogonal rotations of the local L–P–C fibre basis preserved global covariant mismatch energy and curvature to numerical precision, while fixed readout tension changed only modestly (Fig. 2L; Supplementary Fig. 1R–T). The covariant field structure was thus invariant under local basis rotations.

### Relaxational dynamics revealed distinct structural and functional emergence in the miRNA field

We examined the emergence of collective regulatory programmes through relaxation of the miRNA field. Across all eight cancers, global polarity, energy and basin occupancy rapidly reached stable plateaus, indicating relaxation towards cancer-specific attractor-like endpoints (Fig. 3A; Supplementary Fig. 2A–C). Positive and negative polarities denote anti-cancer and pro-cancer orientations, respectively, inferred from miRNA repression of oncogenes and tumour suppressors. PDA and HNSCC showed the strongest anti-cancer relaxation, with final mean polarities of 0.157 and 0.123, respectively. NSCLC, CCRCC, UCEC and CRC also relaxed towards positive polarity, whereas BC remained near-neutral and GBM was weakly pro-cancer oriented (Fig. 3B).

**Fig. 3.**
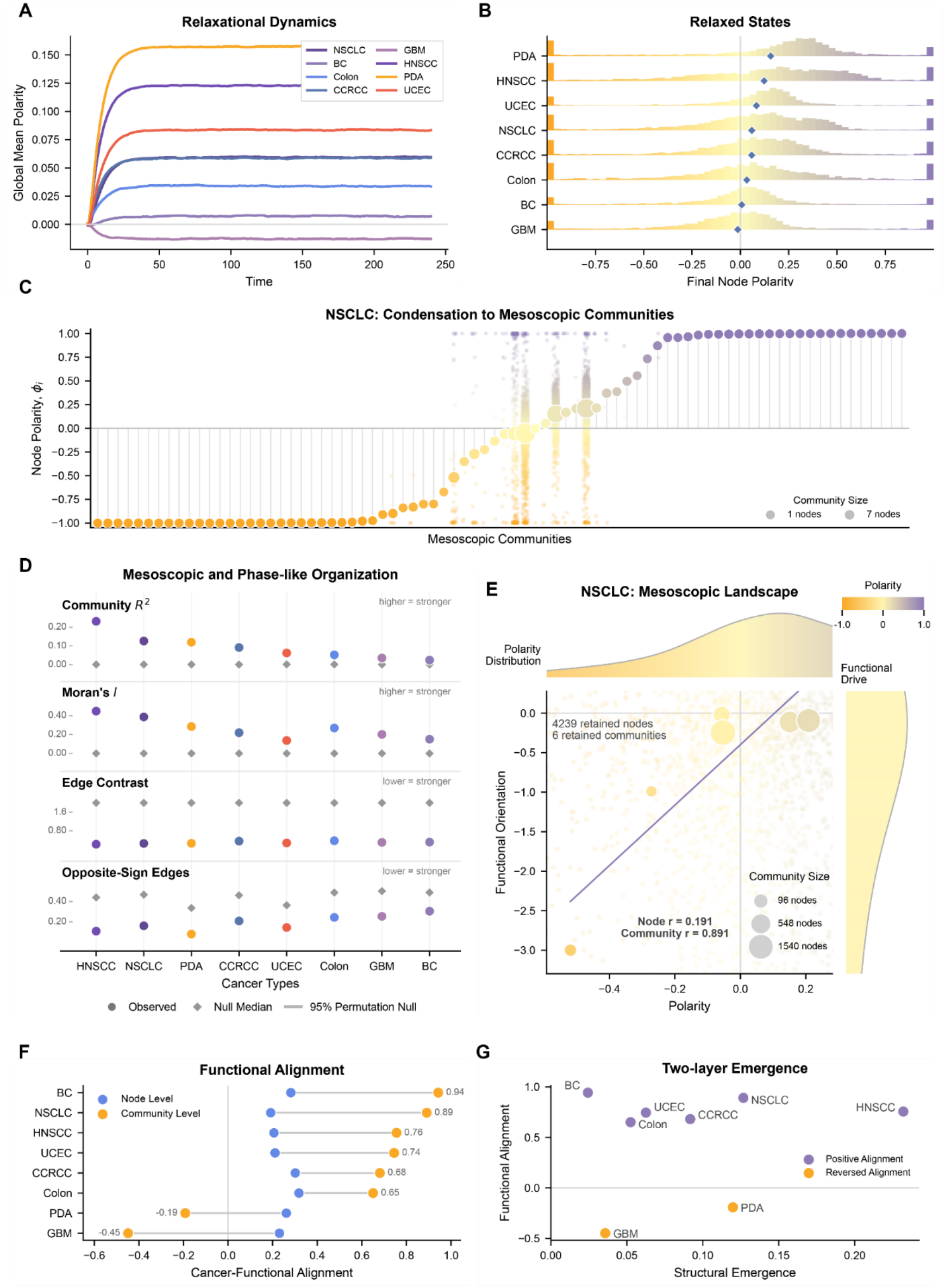
Relaxational dynamics reveal two-layer emergence in the miRNA field. **(A)** Global mean polarity during relaxation for each cancer type. Positive values denote anti-cancer and negative values pro-cancer regulatory orientation. **(B)** Distributions of relaxed node polarity at the final state. **(C)** NSCLC example showing condensation of node polarity into mesoscopic communities; symbol size denotes community size. **(D)** Mesoscopic organization across cancers quantified by community *R*^2^, Moran’s *I*, edge contrast and opposite-sign edge fraction. Coloured circles denote observed values, grey diamonds permutation-null medians and grey intervals 95% permutation-null ranges. **(E)** NSCLC mesoscopic landscape relating relaxed polarity to functional orientation. Marginal distributions show the corresponding polarity and functional-drive densities; bubble area denotes community size. Node- and community-level correlations are indicated. **(F)** Cancer–functional alignment at node and community levels. **(G)** Relationship between structural emergence and community-level functional alignment across cancer types; purple and orange denote positive and reversed functional alignment, respectively.

Relaxation organized local regulatory actions into coherent mesoscopic domains across all eight cancers (Fig. 3C; Supplementary Fig. 2D). Polarity exhibited significant community-level and phase-like spatial organization, together with reduced edge contrast and opposite-sign connectivity relative to shuffled controls (Fig. 3D). HNSCC showed the strongest overall mesoscopic organization, whereas PDA showed the strongest local sign segregation. Complementary measures of community ordering, edge-polarity coherence and dominant-cluster organization supported the same mesoscopic structure (Supplementary Fig. 3A). Mesoscopic organization was weakened upon removal of local interactions, while randomization of regulatory inputs before relaxation produced no significant reduction in seven of the eight cancers, except CRC. The formation of interaction-dependent mesoscopic organization beyond random expectations identified structural emergence across all eight cancers.

To characterize functional emergence, we examined how mesoscopic organization shaped collective regulatory orientation towards oncogenic and tumour-suppressive processes (Fig. 3E). Node-level functional alignment was consistently positive but modest across cancers, whereas community aggregation produced a substantially more differentiated pattern (Fig. 3F; Supplementary Fig. 3B). Functional alignment became strongly positive in BC, NSCLC, HNSCC, UCEC, CCRCC and CRC, but became negative in PDA and GBM despite clear mesoscopic structural organization (Supplementary Fig. 3C). This node-to-community transition remained stable across alternative minimum community-size criteria (Supplementary Fig. 3D). The emergence of collective biological orientations distinct from individual regulatory effects revealed a second, functional layer of emergence.

We further examined the relationship between structural and functional emergence by comparing distinct miRNA combinations. Collective properties became identity-independent when their shared signal dominated identity-dependent variation and aligned with that of the full repertoire. As the number of participating miRNAs increased, sustained structural equivalence was attained in seven cancers, whereas functional equivalence was attained in all eight. Functional equivalence required fewer miRNAs than structural equivalence, a pattern also observed in perturbation responses in seven cancers. These distinct organizational requirements supported functional emergence as a separate layer of collective organization. Together, the two layers revealed interaction dependence, identity independence and combinatorial equivalence as characteristic properties of emergent collective regulation (Fig. 3G).

### Latent geometry resolves miRNA-field emergence into a φ-scaled lateral phase

As relaxational dynamics revealed that miRNA-field emergence could not be fully captured at the mesoscopic level, we moved to a higher-order latent representation, integrating the manifold, fibre, Jacobian, connection, group, energy, and gauge layers into a generalized field defined over 11,990 genes across cancer types (Fig. 4A). Principal component analysis (PCA) of the smoothed generalized matrix yielded an eight-dimensional native latent space, with the first three components explaining 62.3% and all eight components explaining 77.3% of the variance (Fig. 4B). Thus, the multilayer miRNA field was organized into a compact latent geometry that retained rich directional structure across cancers.

**Fig. 4.**
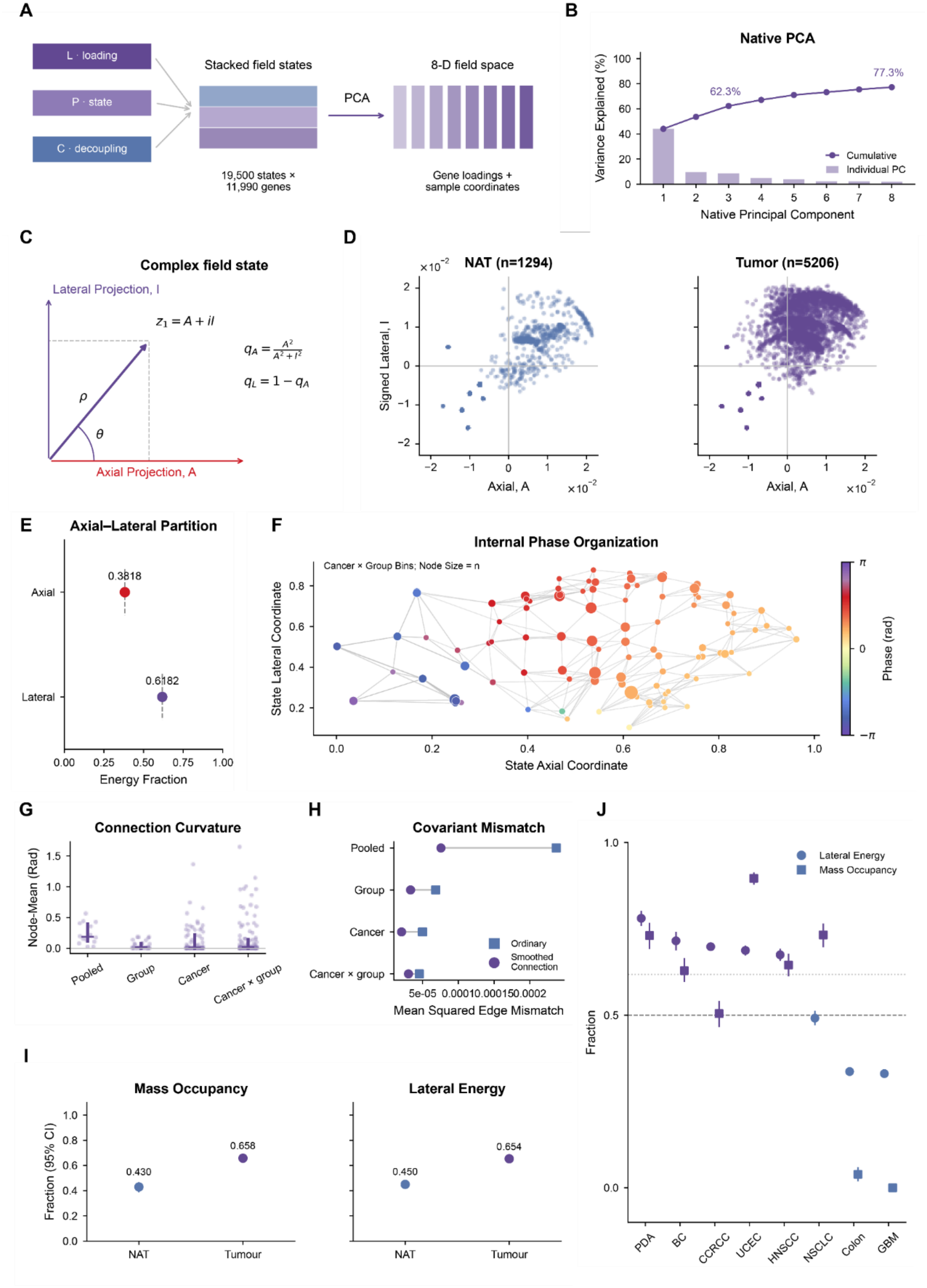
Latent geometry resolves miRNA-field emergence into a φ-scaled lateral phase. **(A)** Construction of the higher-order miRNA-field representation by stacking L-, P- and C-channel states and projecting them by principal component analysis (PCA) into an eight-dimensional native field space. **(B)** Individual and cumulative variance explained by the native principal components. **(C)** Complex field state *z* = *A* + *iL* = *ρe*^*iθ*^ where *A* is projection onto the post-transcriptional repression axis and ℓ the dominant orthogonal lateral component; *q*_*A*_ and *q*_*L*_ denote axial and lateral energy fractions. **(D)** NAT and tumour states in the axial–lateral plane. **(E)** Global axial–lateral energy allocation. **(F)** Coarse-grained internal phase organization; node size denotes state abundance and colour phase angle. **(G)** Mean connection curvature across pooled and stratified representations. **(H)** Mean squared gauge mismatch before and after connection smoothing. **(I)** High-lateral mass occupancy and lateral energy in NAT and tumour states; error bars indicate 95% confidence intervals. **(J)** Cancer-specific lateral energy and high-lateral mass occupancy.

To characterize miRNA function in the lifted space, we defined a post-transcriptional repression axis within the empirical observed-root frame. This axis was derived from genes whose protein output was lower than expected from their mRNA-level change. Each sample was then represented as a complex field state,

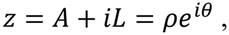

where *A* is the projection onto the repression axis, *L* is the dominant orthogonal residual component, *ρ* is the field amplitude, and *θ* describes axial-to-lateral phase rotation (Fig. 4C, D). The normalized phase therefore defines a U(1)-like phase variable on the lifted miRNA field. In this representation, the axial and lateral energy allocations are given by *cos*^2^*θ* and *sin*^2^*θ*, respectively. Interestingly, the lifted field showed an almost exact φ-scaled partition, with 0.3818 of energy along the axial repression direction and 0.6182 in the lateral component (Fig. 4E). The dominant axial–lateral plane captured most of the full-vector energy across cancer types (Supplementary Fig. 4A).

When treated as a Ginzburg–Landau (GL)-like order parameter, the same complex state produced a bulk energy decomposition with the same axial–lateral allocation (0.382 in axial, 0.618 in lateral). Stratified bootstrap analysis further supported this partition and its proximity to the *ϕ*^−1^ lateral reference (Supplementary Fig. 4B). After coarse-graining the complex states into state-level bins, U(1)-like internal connection analysis revealed non-zero curvature and reduced covariant mismatch across pooled, group-stratified, and cancer-stratified representations (Fig. 4F–H). This shows that the lateral component represents a coherent coupled field degree of freedom with internal phase structure.

Consistently, lateral-shell analysis identified a high-lateral sector whose occupied mass matched the global lateral-energy scale. Threshold scanning showed that this assignment was stable over a broad range of lateral cutoffs (Supplementary Fig. 4C). Tumour samples preferentially redistributed into this sector: high-lateral occupancy increased from 0.430 in NAT to 0.658 in tumour, while lateral energy increased from 0.450 to 0.654 (Fig. 4I). Thus, tumour states were both more lateral in their energy allocation and more frequently positioned within the lateral corridor. The extent of this redistribution varied across cancer types: PDA, BC, CCRCC, UCEC and HNSCC were lateral-dominant, NSCLC occupied a more balanced axial–lateral regime, whereas CRC and GBM remained relatively more axial (Fig. 4J).

Together, these results resolve miRNA-field emergence as a coupled axial–lateral process. Axial protein-residual repression provides the biological anchor, whereas the dominant φ-scaled lateral phase captures the higher-order organization of miRNA dysregulation across cancer types.

### Cell cancerization resolves into shared reorganization corridors and distinct tumour-promoting geometries

After characterizing molecular-level emergence through the miRNA field, we extended the analysis to cellular-level emergence by representing cell cancerization as a structured field on the same pan-cancer base manifold. We integrated regulatory transition channels from miRNA, transcription factors (TFs) and methylation-gated regulation with state-displacement channels from RNA, protein and methylation, yielding a seven-channel cancerization field over 11,990 genes (Fig. 5A). The largest energy fractions were occupied by methylation-gated regulation, miRNA transition and RNA displacement after channel-wise standardization. Ordinary vector mismatch decreased from 1.3035 to 0.7983 after covariant transport, with mean subspace overlap of 0.7859 and non-zero triangle holonomy curvature of 0.2508 (Fig. 5B, 5C). Similar non-zero curvature was observed across cancer-specific fields. Removal of the miRNA transition component altered local field directions while preserving the overall angular distribution and a concentrated covariance spectrum. These results support a well-structured multi-channel gauge-like organization of the cancerization field–connection pair.

**Fig. 5.**
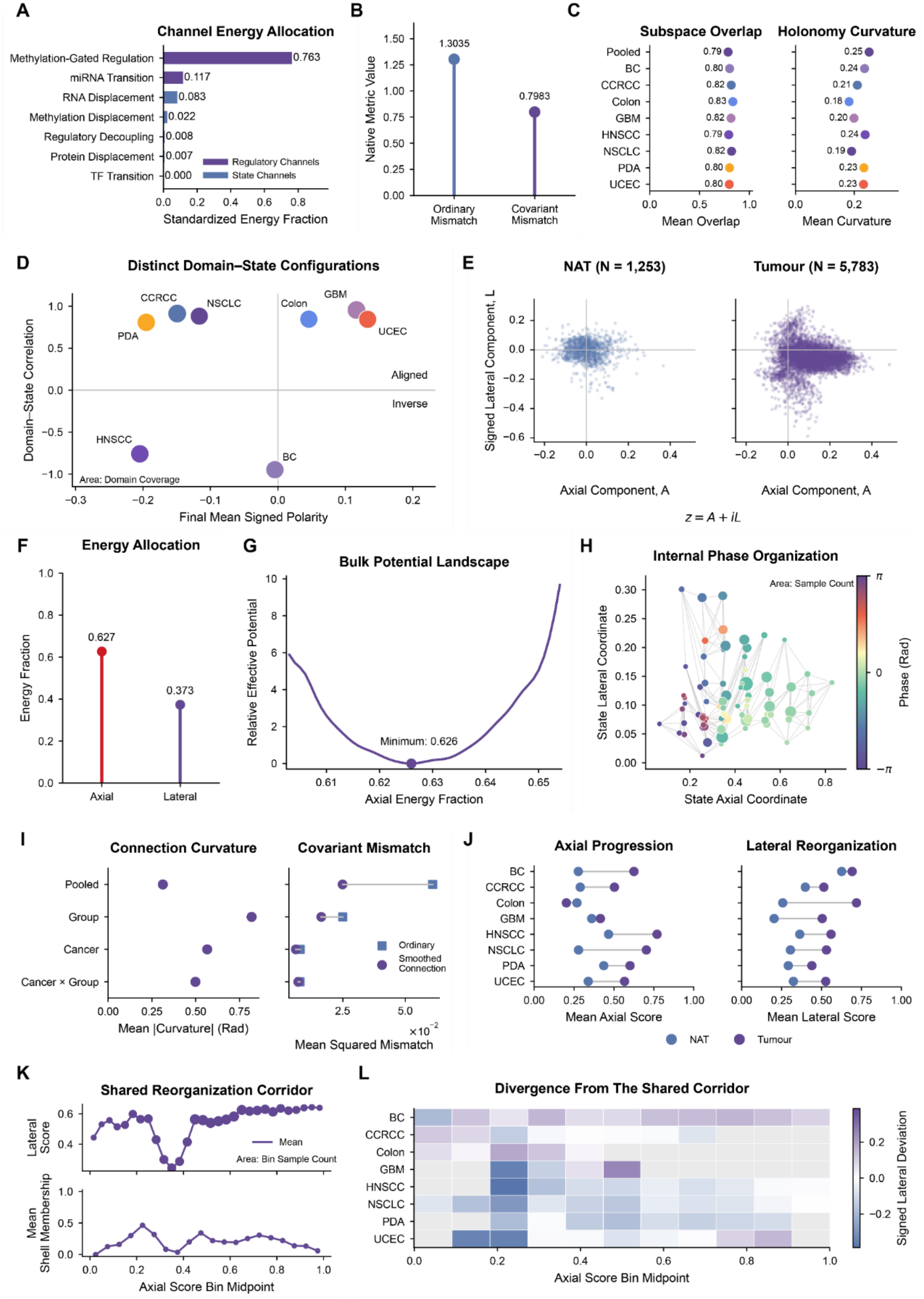
Cell cancerization resolves into shared reorganization corridors and distinct tumour-promoting geometries. **(A)** Standardized energy allocation across seven cancerization-field channels integrating regulatory transitions and state displacement. **(B)** Native mismatch before and after covariant transport. **(C)** Cancer-specific subspace overlap and triangular holonomy curvature. **(D)** Relaxed domain configurations positioned by final mean signed polarity and domain–state correlation; point area denotes domain coverage. **(E)** NAT and tumour states in the axial–lateral complex plane. **(F)** Global energy allocation between axial cancer progression and lateral reorganization. **(G)** Relative effective potential as a function of axial energy fraction; point marks the fitted minimum. **(H)** Coarse-grained internal phase organization; point area denotes sample count and colour phase angle. **(I)** Mean connection curvature and covariant mismatch at pooled, group-, cancer- and cancer-by-group resolutions. **(J)** Paired NAT and tumour mean axial and lateral scores across cancer types. **(K)** Shared reorganization corridor along the axial cancerization coordinate. Upper, mean lateral score; lower, mean shell membership. Point area denotes bin sample count. **(L)** Cancer-specific signed deviation from the shared lateral corridor across axial bins.

We next examined relaxation and structural condensation of the fused cancerization field across cancer types. Relaxation of signed transition polarity rapidly approached stable plateaus, with final-step fluctuations remaining small for both polarity and energy (Supplementary Fig. 5A). The relaxed endpoints were cancer-specific: UCEC, GBM and CRC converged to positive polarity (0.046–0.133), whereas HNSCC, PDA, CCRCC and NSCLC converged to negative polarity (−0.205 to −0.117); BC remained near neutral (Fig. 5D). The relaxed states subsequently condensed into mesoscopic graph domains, with the extent of condensation varying across cancers (Supplementary Fig. 5B). Coupling these domains to the independent cell-state displacement axis revealed distinct routes towards pro-cancerized configurations: UCEC, GBM and CRC combined positive relaxed polarity with aligned domain–state organization, whereas NSCLC, PDA, CCRCC and BC reached the same pro-cancerized organization through anti- or near-neutral polarity coupled to inverse domain–state alignment. Thus, cancer types converged on a common pro-cancerized organization through distinct combinations of regulatory polarity and mesoscopic state alignment.

We lifted the field into a shared latent space for geometric analysis. In this representation, cell cancerization resolved into an axial component capturing progression along the global malignant direction defined by oncogenes and tumour suppressors, and a lateral component capturing reorganization within the shared transition space (Fig. 5E). Each sample was represented as a complex process state.

The lifted cancerization process also showed a golden ratio-scaled axial–lateral energy allocation, with 0.627 of energy in the axial component and 0.373 in the lateral component (Fig. 5F). Stratified bootstrap analysis supported this allocation, with mean axial energy = 0.627 and a 95% interval of 0.613–0.640 (Supplementary Fig. 5C). When treated as a GL-like order parameter, the same complex state produced a bulk free-energy minimum near 0.626, indicating that the axial–lateral partition was selected as a stable process state (Fig. 5G). U(1)-like internal connection analysis after coarse-graining also revealed the coherent phase structure as well as non-zero curvature across the state graph (Fig. 5H, I). Together, these results indicate that the cancerization field is an internally structured geometric field.

NAT and tumour samples occupied different positions within this structured cancerization geometry. Across all eight cancers, tumour samples showed higher axial scores than NAT. In contrast, lateral allocation decreased from NAT to tumour in CCRCC, HNSCC, NSCLC and PDA, but increased in BC, CRC, GBM and UCEC (Fig. 5J). Ordering samples by axial score revealed an intermediate region of elevated lateral occupancy, followed along the inferred axis by cancer-specific divergence. This bin-wise analysis revealed a shared intermediate corridor in which lateral occupancy increased as axial score advanced, indicating a transient high-reorganization state (Fig. 5K, L). After this corridor, lateral occupancy declined and trajectories diverged into cancer-specific tumour-state branches (Supplementary Fig. 5D). Together, these results support a geometrically ordered model of cancerization-associated reorganization, in which axial progression first drives shared lateral reorganization, followed by lateral release and divergence into cancer-specific pro-cancerized branch geometries.

### Molecular and cellular cancerization converge on a shared H4-transposed emergence geometry

The molecular miRNA field and the cellular cancerization field converged on a common higher-order latent geometry (Fig. 6A). At the level of global modes, their low-frequency graph-Laplacian spectra were strongly aligned across the first 80 modes, with cosine similarity of 0.980, Pearson correlation of 0.974 and near-perfect rank correspondence (Fig. 6B, Supplementary Fig. 6A). Their covariance spectra showed the same agreement, with cosine similarity of 0.7681 and cumulative distribution function root-mean-square error (CDF-RMSE) of 0.1883 (Fig. 6C). This correspondence extended from global spectra to local geometry. When 5,000 local direction vectors were extracted from each field in 4D and 8D latent test spaces, the pairwise absolute inner-product distributions were nearly indistinguishable, with Gram abs-dot histogram cosine similarities of 0.9982 and 0.9987, respectively. The corresponding Gram eigen-spectra were similarly aligned, with cosine similarities of 0.9909 and 0.9975. Direct comparison of the biological angle distributions yielded cosine similarity of 0.999, Jensen–Shannon (JS) distance of 0.0229 and CDF-RMSE of 0.0086 (Fig. 6D). Thus, miRNA regulation and cellular cancerization shared a common latent grammar that coupled global mode structure to local angular organization.

**Fig. 6.**
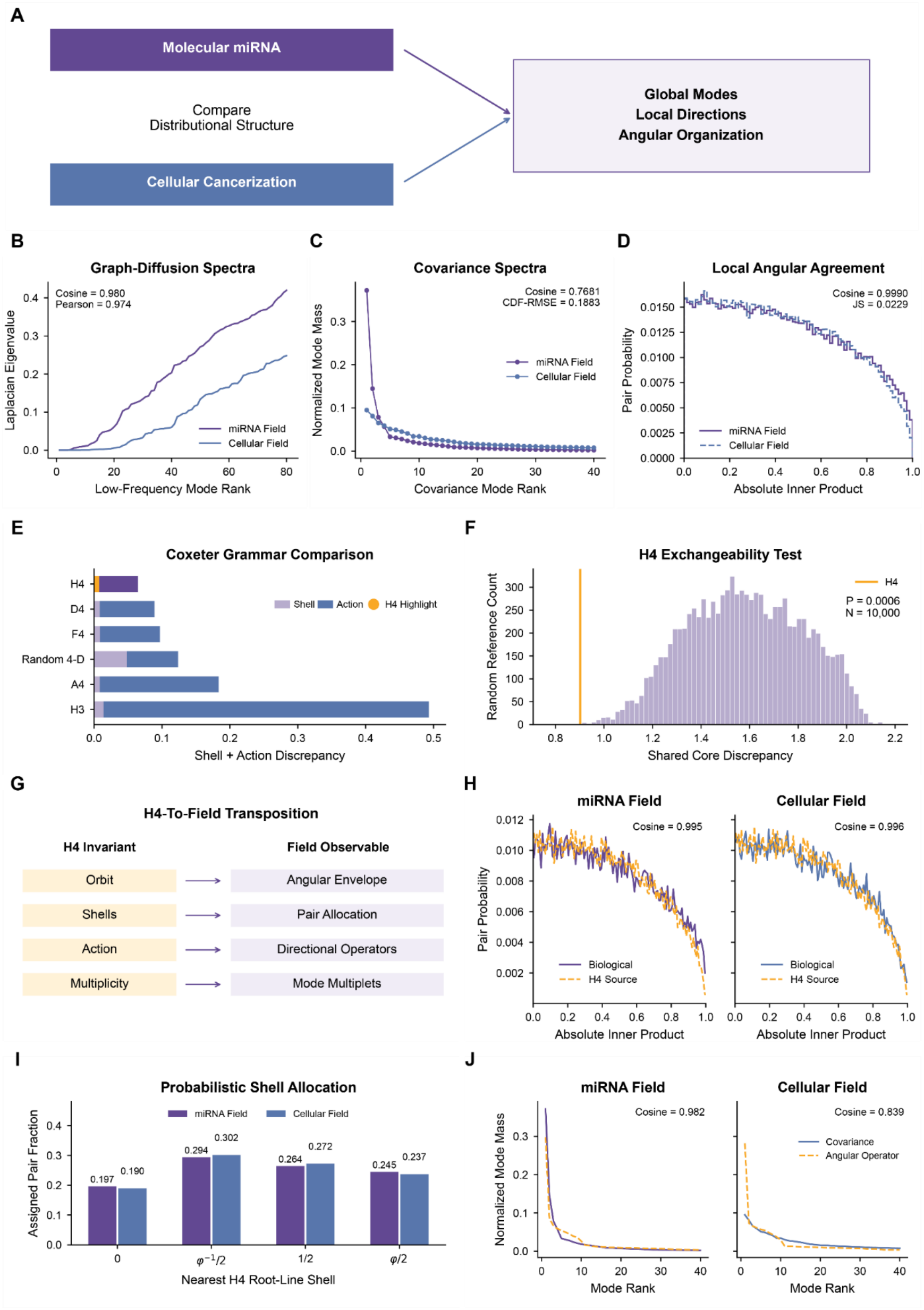
Molecular and cellular cancerization converge on a shared H4-transposed emergence grammar. **(A)** Framework for comparing the molecular miRNA and cellular cancerization fields through global modes, local directions and angular organization. **(B)** Low-frequency graph-diffusion spectra of the two fields. **(C)** Normalized covariance-mode spectra. **(D)** Distributions of absolute inner products between local latent directions. **(E)** Comparison with candidate Coxeter source grammars using shell- and action-associated discrepancies; H4 is highlighted. **(F)** Monte Carlo test of the H4 shared-core discrepancy against 10,000 random reference geometries; orange line, H4. **(G)** H4-to-field transposition: orbit, shell, action and multiplicity are represented as angular envelope, pair allocation, directional operators and mode multiplets, respectively. **(H)** Biological local-angle distributions compared with the H4-derived angular envelope for the miRNA and cellular fields. **(I)** Probabilistic assignment of biological direction pairs to the nearest principal H4 root-line shell. **(J)** Covariance-mode spectra compared with spectra generated by the corresponding angular operators.

This shared grammar carried a *ϕ*-organized spectral partition. In the miRNA covariance spectrum, cumulative mode mass reached 0.356 at mode 1, 0.495 at mode 2 and 0.625 at mode 4, approaching *ϕ*^−2^, 1/2 and *ϕ*^−1^, respectively. In the cellular cancerization field, the same landmarks appeared at shifted mode scales, with cumulative masses of 0.367 at mode 2, 0.505 at mode 3 and 0.615 at mode 5 (Supplementary Fig. 6A). The two fields therefore expressed the same *ϕ*-structured mode grammar at different biological scales.

The repeated *ϕ* landmarks motivated comparison of the shared spectral scaffold with icosahedral-compatible geometries. We therefore compared the shared latent geometry with candidate Coxeter source grammars using two structural quantities that are intrinsic to Coxeter systems and represented in the biological fields: orbit–shell organization, assessed through spectral partitioning, and root-angle organization, assessed through local angular organization. Under this fixed comparison, H4 showed the smallest joint discrepancy across the tested Coxeter source grammars (Fig. 6E). In a Monte Carlo test, H4 fell in the extreme null tail for the shared core score (P = 6.0 × 10^−4^) (Fig. 6F). These comparisons identified H4 as the most compatible source geometry among the tested Coxeter grammars, supporting an H4-transposed representation of the shared molecular–cellular field.

In this transposed system, the H4 orbit appears as a continuous angular envelope, shell structure as probabilistic pair allocation, action structure as transition-like directional organization, and multiplicity as eigenmode multiplets (Fig. 6G). The H4 full-orbit angular envelope reproduced the biological local-direction envelopes of both systems, matching the miRNA and cell-cancerization angle distributions with cosine similarities of 0.995 and 0.996, respectively (Fig. 6H). The principal H4 root-line shells, 0, 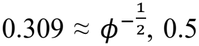 and 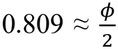, captured nearly identical biological pair allocations: 0.197, 0.294, 0.264 and 0.245 in the miRNA field, and 0.190, 0.302, 0.272 and 0.237 in the cell-cancerization field (Fig. 6I). Angular coupling matrices derived from pairwise directional similarity further recapitulated the covariance spectra of the corresponding biological fields, with a cosine similarity of 0.982 and JS distance of 0.0210 for the miRNA field, and a cosine similarity of 0.839 and CDF-RMSE of 0.0322 for the cell-cancerization field (Fig. 6J). Spectral multiplicity was likewise preserved in transformed form, with 18 covariance-eigenvalue clusters, including 5 repeated clusters, in the miRNA field, and 15 clusters, including 6 repeated clusters, in the cell-cancerization field (Supplementary Fig. 6C). Together, these results show that H4 provides a transposed emergence grammar linking orbit, shell, action and multiplicity to angular organization, pair-shell allocation, transition-like operators and eigenmode multiplets.

We therefore define the shared cross-scale latent geometry as an H4-transposed latent grammar. For each biological level *s*, the observed field *X*_*s*_ is lifted into a latent state space:

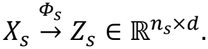

The latent field supports both a graph-diffusion operator and a covariance-mode operator. Local biological directions are defined as normalized latent displacements. The H4-transposed grammar maps H4 invariants into biological field observables,

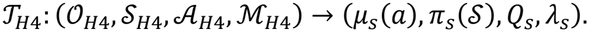

where *O*_*H*4_ denotes the H4 orbit, *S*_*H*4_ = 0, *ϕ*^−1^/2,1/2, *ϕ*/2 denotes the principal shell grammar, *A*_*H*4_ denotes action/reflection structure, and ℳ_*H*4_ denotes multiplicity. After transposition, these appear in the biological field as the angular distribution *μ*_*s*_(*a*), shell allocation *π*_*s*_(*S*), transition-like directional operators *Q*_*s*_, and spectral multiplets *λ*_*s*_. In the functional complex plane, each sample state is written as:

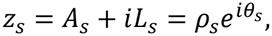

where *A*_*s*_ is the axial biological component and *L*_*s*_ is the lateral reorganization component. The corresponding axial and lateral energies are:

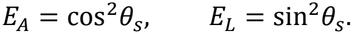

This representation places molecular miRNA regulation and cellular cancerization within one H4-transposed latent geometry.

### Physiological ageing and sEV recovery unfold within a shared emergence geometry

The same latent geometry extended to physiological ageing and intervention response. We analysed 90,225 high-quality single-nucleus transcriptomes from fat, hippocampus and liver across young, aged and sEV-treated mice, resolving 28 tissue-specific cellular populations across adipose, neural and hepatic compartments (Fig. 7A, B; Supplementary Fig. 7A, B). Aggregation within each sample and cell type yielded 1,134 metacell-level tissue states, providing a physiological state field that preserved organ architecture while reducing single-cell noise.

**Fig. 7.**
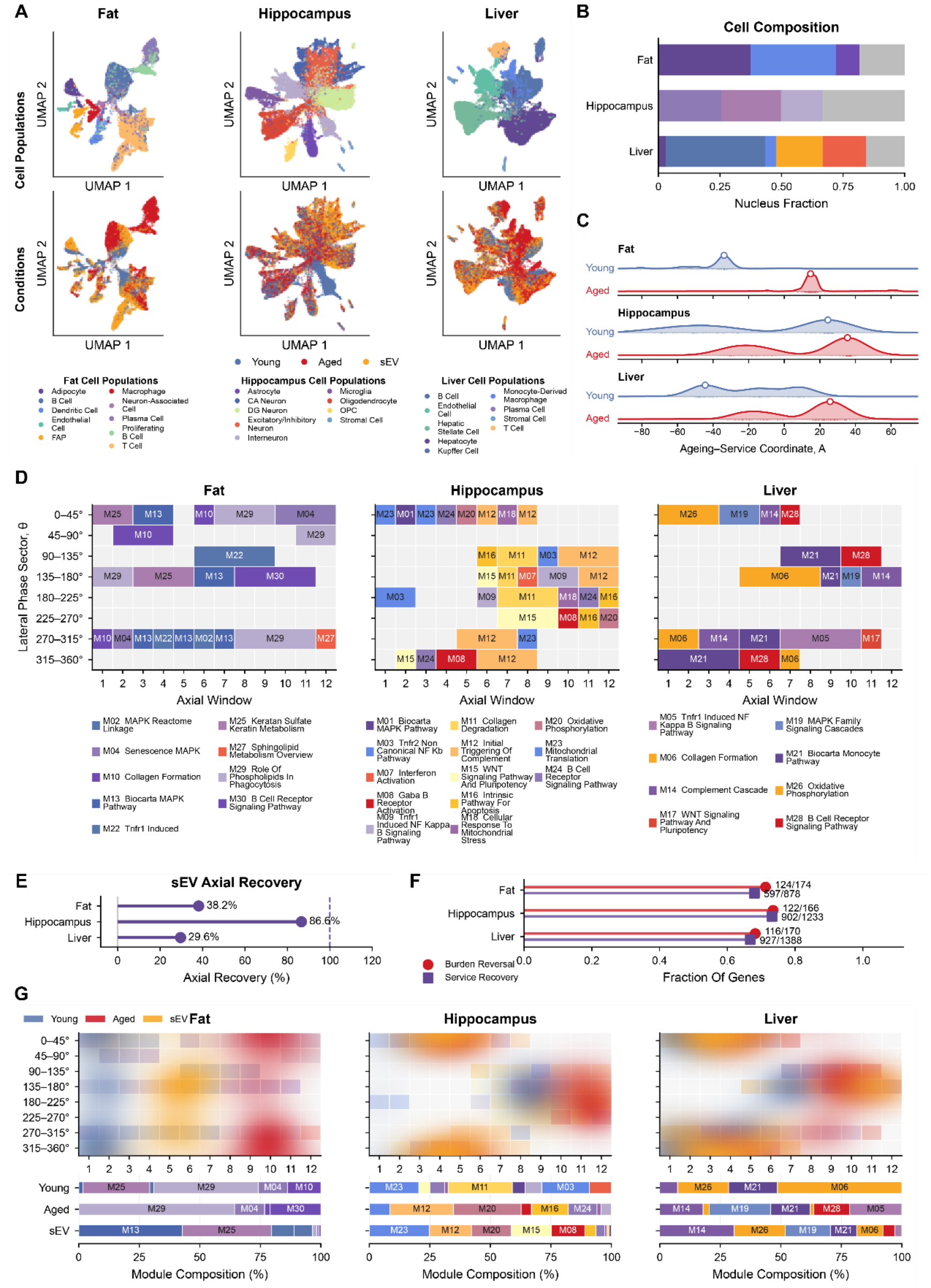
Physiological ageing and sEV recovery unfold within a shared axial–lateral emergence field. **(A)** UMAP representation of 90,225 single-nucleus transcriptomes from fat, hippocampus and liver of young, aged and small-extracellular-vesicle (sEV)-treated mice, coloured by cell population (top) or condition (bottom). **(B)** Relative nucleus composition across tissues. **(C)** Distribution of the ageing–service axial coordinate in young and aged states. **(D)** Tissue-specific lateral organization across axial windows and phase sectors; labelled blocks denote dominant molecular programmes. **(E)** Axial recovery after sEV treatment, expressed as the fraction of the Young-to-Aged displacement restored towards the young, service-preserving state. **(F)** Gene-level recovery. Red, fraction of ageing-burden genes reversed; purple, fraction of service-decline genes recovered. Labels indicate recovered genes over the corresponding evaluated gene set. **(G)** Condition-resolved axial–phase landscapes (top) and molecular-programme composition (bottom) for fat, hippocampus and liver. Colours in the upper panels denote Young, Aged and sEV states; colours in the lower panels denote molecular modules.

For each tissue, we defined an ageing–service axis that coupled ageing-associated burden to tissue functional capacity. The burden pole was anchored by ageing genes from curated ageing resources, whereas the functioning pole represented adipocyte endocrine and metabolic functions in fat, synaptic transmission and plasticity in hippocampus, and secretory and metabolic functions in liver (Fig. 7C). Axial projection distinguished young and aged states across tissues. Fat exhibited the largest centroid displacement, followed by liver, whereas hippocampus showed a smaller displacement within a broader, bimodal distribution. Thus, axial position resolved physiological ageing as a coordinated movement of burden accumulation and tissue-functioning decline.

Phase stratification of the lateral plane revealed tissue-specific functional organization along the ageing–service axis (Fig. 7D). Fat was characterized by recurrent MAPK signalling, collagen formation and phospholipid metabolism associated with phagocytosis. Hippocampus exhibited a more heterogeneous landscape comprising mitochondrial translation, oxidative phosphorylation, complement activation, apoptosis and GABA receptor signalling. Liver showed more phase-restricted organization involving oxidative phosphorylation, collagen formation, complement and receptor-mediated immune signalling.

sEV treatment reversed 38.2%, 86.6% and 29.6% of the ageing-associated axial centroid displacement in fat, hippocampus and liver, respectively (Fig. 7E). Despite these axial shifts, treated distributions retained distinct peak structures rather than uniformly converging on the young reference (Supplementary Fig. 7C, D). At the gene level, ageing-associated expression changes were reversed in 124 of 174 burden genes and 597 of 878 service genes in fat, 122 of 166 and 902 of 1,233 in hippocampus, and 116 of 170 and 927 of 1,388 in liver (Fig. 7F; Supplementary Fig. 7G).

The lateral distributions further distinguished tissue-specific responses to sEV treatment (Fig. 7G; Supplementary Fig. 7E, F). Fat redistributed towards MAPK signalling and extracellular matrix remodelling programmes. Hippocampus showed increased representation of mitochondrial translation and WNT-associated programmes, while liver redistributed towards complement- and oxidative-phosphorylation-associated sectors. Together, these results resolve tissue recovery as partial axial reversal accompanied by organ-specific functional reorganization.

## Discussion

### A recursive hierarchy and an operational test of biological emergence

Emergence theory explains how local interactions give rise to higher-level behaviour through collective variables, coarse-graining and order parameters^6,15,16,25,26^. Applied to biology, it has yielded attractor models of regulatory circuits, landscape–flux descriptions of cell fate and critical-transition analyses of differentiation^13,14,27-29^. Yet these approaches typically examine a single predefined organizational level, and do not directly address how a collective formed at one level becomes an effective component of the next.

We therefore defined biological levels recursively, by their agents, effective variables and functional outputs. Molecular actions form regulatory programmes; these programmes participate in cellular-state transitions; and cellular states and populations generate tissue–organ function. Cross-level correspondence need not, as a result, involve the same molecules or mechanisms. What can be compared is how local effects become collectively organized.

Neither a manifold nor a converged dynamical state demonstrates emergence on its own. Nonlinear graph dynamics can stabilize or form domains simply because relaxation and neighbourhood coupling are built into the model. We therefore combined four lines of evidence: dynamic stabilization, mesoscopic condensation, excess organization over topology- and field-preserving null models, and coupling to an independently defined higher-level function. Each element has precedent. Stable attractors and relaxation underlie dynamical-systems and phase-transition accounts of biological organization^13,14,25,28,30^; domain formation and collective modes are standard signatures of mesoscopic order^25-27^; network null models separate interaction-dependent organization from topology or degree effects^27,31^; and order parameters acquire biological meaning by coupling microscopic organization to a macroscopic functional variable^29,32^. The advance here is their integration into a single empirical criterion for high-dimensional biological effect fields.

Under this criterion, structural emergence denotes the stable, non-random condensation of local effects into mesoscopic domains, whereas functional emergence requires that those domains additionally couple to an independent biological orientation. This distinction matters because organized structure can form without acquiring the same function in every context. Field dynamics thus offers an operational answer to whether emergence forms, rather than merely whether a model converges.

### Effect-field geometry reveals and compares the organization of emergence

Existing methods resolve complementary aspects of biological organization. Network biology describes interaction topology^30^; manifold and trajectory methods locate states and infer progression^4,9,33,34^; RNA velocity estimates local direction^11^; and landscape–flux theories describe attractors, transition paths and non-equilibrium flow^13,14,35^. Connection-based manifold methods can compare local vectors across neighbouring coordinate frames^36^. None of these approaches, however, was designed to integrate how heterogeneous biological effects are transported between local contexts, mixed across regulatory channels, altered along different paths and compared across organizational levels.

We developed effect-field geometry to close this gap, and its variables carry direct biological interpretations. The base manifold specifies which genes, cellular states or tissue states are locally comparable. The effect field represents the regulatory or functional actions associated with them. A connection maps those actions between neighbouring contexts, while covariant mismatch measures the residual biological reorganization that remains after differences in local representation have been accounted for. Holonomy and curvature quantify path dependence—that is, whether reaching the same state through different routes produces different channel organization.

The axial–lateral representation provides a complementary, process-level mapping. The axial coordinate denotes progression along a biologically specified transition—post-transcriptional repression, malignant progression, or increasing ageing burden with declining organ service. The lateral coordinate denotes the dominant reorganization not explained by that progression. A lateral corridor therefore marks a region of enhanced plasticity or multichannel reorganization, whereas branch formation marks stabilization into alternative system-level outcomes. These variables separate movement towards a phenotype from changes in the organization through which that phenotype becomes accessible.

The broader contribution of effect-field geometry is cross-system integration. miRNA regulation, cellular cancerization and organ ageing contain different components and outputs, yet each can be transformed into common relational observables: local effect variation, transport, channel mixing, covariant mismatch, path dependence, axial progression, lateral reorganization and spectral organization. Effect-field geometry therefore does not unify biological systems through shared molecules; it provides a common quantitative architecture for comparing how system-specific components become collectively organized. In this sense, it addresses both how emergence is organized within a system and which aspects of that organization recur across biological levels.

Recurrent angular, shell and spectral relations in the molecular and cellular fields further supported a candidate H4-derived latent geometric scaffold. This scaffold is not the foundation of effect-field geometry, nor a criterion for emergence; it is a candidate higher-order mathematical representation of the recurrent relations that the geometry reveals. The φ-related axial–lateral allocations are likewise candidate geometric features, not necessary or sufficient conditions for emergence. The general framework therefore remains valid regardless of whether H4- or φ-related organization proves universal.

### From altered components to cancerization, organ ageing and recovery

Cancer research has progressed from driver mutations and hallmark capabilities to recurrent transcriptional programmes, lineage plasticity and high-plasticity transitional states^22,37-39^. These approaches identify mechanisms and heterogeneous states, but do not directly separate malignant progression from the reorganization that enables alternative malignant outcomes. The axial–lateral representation draws this distinction: a shared lateral corridor denotes coordinated reorganization preceding cancer-specific branches, rather than merely another intermediate cluster. It therefore suggests that suppressing an oncogenic component is not necessarily equivalent to redirecting the organized process of cancerization.

Ageing research has advanced along a similar path, through molecular and cellular hallmarks and single-cell atlases of tissue-specific change^40-43^. Although the expanded hallmarks encompass intercellular and systemic processes, most are framed as mechanisms of damage, adaptation or cellular dysfunction rather than as a quantitative definition of organ-level decline. Single-cell atlases resolve which cell populations and programmes change, but do not directly measure the relation between accumulated ageing burden and the loss of the service an organ provides.

The burden–service geometry supplies this missing organ-level object. It characterizes ageing as directed movement towards greater burden and reduced tissue service, while lateral organization identifies the organ-specific routes through which that decline occurs. To our knowledge, this offers a first explicit geometric representation that integrates ageing burden, organ service and orthogonal tissue reorganization within a single quantitative state field.

The same distinction reshapes how recovery is interpreted. Rejuvenation is commonly assessed through the reversal of molecular age, cellular hallmarks or youthful expression signatures^44-46^. The intervention-associated states observed here instead moved towards preserved service through organ-specific branches, without uniformly reconstructing the young state. Functional recovery may therefore represent redirection into a favourable organized configuration rather than literal reversal along the ageing trajectory.

In summary, the findings of this study have three broader theoretical implications. First, emergence itself becomes an object of study. Traditionally, emergence has been identified retrospectively through novel properties appearing at a higher level. However, if lateral organization is itself the geometric manifestation of emergence, then it may be possible to identify the formation of emergence directly at the current level, without waiting for higher-level properties to become apparent. We may even quantitatively characterize the formation of such organization. Second, the basic units of a biological hierarchy can be effects rather than material entities. This is the most profound implication of combinatorial equivalence. The fact that ABC and BCD can generate equivalent collective effects means that, from the perspective of a higher level, the truly meaningful unit is the effect they jointly realize. Material components serve as the carriers through which this effect is realized, whereas the organization itself possesses a relatively independent mode of existence. This provides a new theoretical explanation for how biological systems maintain their functions despite continuous molecular turnover, fluctuations in component abundance, and environmental changes. Third, emergence across biological levels may follow a unified generative principle. From collective miRNA regulation and the reorganization of molecular effects during carcinogenesis to tissue function and its age-related changes, the biological phenomena we investigate span different scales, yet they can all be understood in terms of the collective organization and reconfiguration of effects. If this principle applies recursively across scales, biological hierarchy itself can be understood as the result of effects being continuously organized, emerging, and re-entering subsequent rounds of organization.

Together, these analyses establish a three-step framework: the recursive hierarchy defines the cross-level problem; manifold–effect-field dynamics tests whether emergence forms; and effect-field geometry reveals its organizational basis while converting biologically distinct emergence processes into comparable relational structures. This provides a potential general architecture for studying biological emergence across systems and levels, without requiring shared components or mechanisms.

## Data availability

The single-nucleus RNA sequencing data generated in this study have been deposited in the Gene Expression Omnibus (GEO) under accession number GSE355700. Public molecular datasets were obtained from The Cancer Genome Atlas (TCGA), the Clinical Proteomic Tumor Analysis Consortium (CPTAC) and GEO, with dataset and project identifiers listed in Supplementary Table 1. Additional data sources and reference gene sets are described in the Methods.

## Code availability

The code used for data processing and analysis in this study is available at https://github.com/Lazy-puppy/Life-Emergence.

## Acknowledgements

We are grateful to Hongtao Yu (West Lake University), Li Yu (Tsinghua University), Daping Chu (Cambridge University) and Xiangang Wan, Yuqiang Ma, Bogen Wang, Xiaosong Ma (School of Physics, Nanjing University), Dangsheng Li (Shanghai Academy of Natural Sciences) for their intellectual comments of the study. This work was supported by grants from the CAMS Innovation Fund for Medical Sciences (No. CIFMS-2021-I2M-5-015), the National Natural Science Foundation of China (32341007, 91857000, 32022015, 82603048), and the “Open Competition to Select the Best Candidates” Key Technology Program for Nucleic Acid Drugs of NTICB (Grant No. 2022HS02008).

## Author contributions

N.H.Z. contributed to the development and extension of the theoretical and computational framework, performed all computational analyses, curated and analysed the data, prepared the figures and wrote the original manuscript. Y.L., S.L. and X.C. performed the experimental procedures for single-nucleus RNA sequencing. Y.J. and Y.K. contributed to the preprocessing of single-nucleus RNA sequencing data. M.D reviewed the computational code for correctness, clarity and consistency. J.H. contributed to manuscript writing. Z.Z. generated the original Figure1, participated to write manuscript. C.Y.Z. conceived and designed the study, formulated the theoretical concepts, analysed the data, wrote and finalized manuscript, provided supervision and secured funding. All authors read and approved the final manuscript.

## Declaration of generative AI and AI-assisted technologies

ChatGPT was used as an assistive tool to facilitate code development, debugging, computational workflows and language polishing. All AI-assisted work was conducted under the direction of the authors and iteratively reviewed, refined and verified. The scientific concepts, theoretical framework, study design, data collection, analytical strategies, interpretation of results and scientific conclusions were developed by the authors. The authors take full responsibility for the accuracy, integrity and reproducibility of the work.

## Methods

### Study design

We investigated biological emergence across three organizational levels (Fig. 1A, 1B). At the molecular level, we reconstructed miRNA regulatory action fields during cancerization. Separately, at the cellular-state level, we reconstructed a multichannel cancerization field integrating distinct molecular regulatory systems. These two data-induced analyses provided independent entry points for identifying shared state–action geometry and evaluating a candidate H4-transposed latent organization (Fig. 1C).

The candidate geometry was fixed before its application to the tissue-organ level. We then examined physiological ageing and sEV intervention in adipose tissue, hippocampus and liver, testing whether the same geometric organization could resolve ageing-associated burden–service displacement, tissue-specific lateral reorganization and intervention-associated recovery states. This design separated the reconstruction of candidate geometric organization from its subsequent evaluation in an independent biological system (Fig. 1D).

### Pan-cancer gene manifold

A common gene-state manifold was constructed from normal-adjacent tissue (NAT) and tumour mRNA profiles across eight cancers (Supplementary Table 1).

For each gene *g* in cancer type *c*, three non-directional expression statistics were calculated: the midpoint between NAT and tumour median expression, the pooled expression variance and the pooled interquartile range,

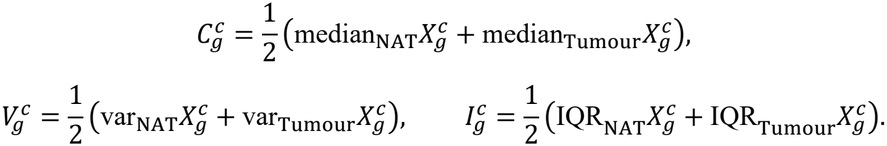

Genes present in all NAT and tumour matrices across the eight cancers were retained. Six features per gene were calculated: the median and interquartile range across cancers of the expression midpoint, log(1 + variance) and log(1 + interquartile range).

Missing features were imputed by the across-gene median. Genes with zero total absolute feature magnitude were excluded, and the six features were standardized across genes.

An 80-nearest-neighbour graph was constructed in the standardized feature space using Euclidean distances and Gaussian affinities,

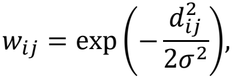

where *d*_*ij*_ is the Euclidean distance between genes *i* and *j*, and *σ* was defined as the median of all positive k-nearest-neighbour distances. The directed neighbour graph was symmetrized by taking the elementwise maximum of each edge and its reverse edge. Self-loops were removed.

Affinity threshold selection and local geometric diagnostics are described in Supplementary Methods S1.

Spectral embedding was performed on the largest connected component using the normalized graph Laplacian,

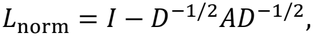

where *A* is the weighted adjacency matrix and *D* is the diagonal weighted-degree matrix. The smallest non-trivial eigenvectors of *L*_norm_ were used as manifold coordinates, retaining up to six dimensions. Each coordinate was oriented to have a non-negative mean.

### miRNA effect field

Each gene on the largest connected component was assigned a three-channel fibre comprising miRNA regulatory loading (L), protein abundance state (P) and NAT-to-tumour RNA–protein decoupling (C).

Gene identifiers were harmonized across RNA and protein matrices; duplicate genes were represented by their first occurrence and non-finite values were replaced by zero. Samples were analysed within each modality.

RNA and protein abundances were min–max normalized separately using global extrema across cancers on the common gene set (Supplementary Methods S2).

RNA and protein values were clipped to [0, 1]. miRNA expression retained its original scale.

The protein-state coordinate was the globally normalized protein abundance averaged across protein samples.

RNA–protein decoupling was estimated from cancer-specific NAT and tumour group means, using the change in normalized RNA–protein discrepancy,

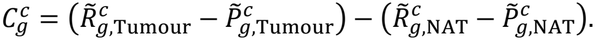

The gene-level decoupling coordinate was averaged across cancers.

miRNA loading was calculated from expression and predicted miRNA–target binding strengths. Duplicate interactions were represented by the maximum score; retained scores were min–max normalized across interactions. For each miRNA sample, loading was

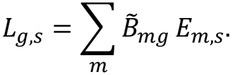

Gene-level loading was averaged across miRNA samples.

The three fibre channels were z-score standardized across genes.

Zero standard deviations were replaced by one and residual non-finite standardized values by zero.

### Field connection and curvature

Local fibre variation was estimated by ridge regression of fibre displacements on spectral-coordinate displacements from each gene to its graph neighbours.

With local displacement matrices X and Y, the fitted linear map was

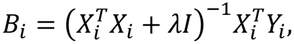

The fibre Jacobian was the transpose of the fitted map, using a ridge penalty of 10^−4^.

The Jacobian has three rows and d columns, corresponding to fibre channels and spectral coordinates, respectively. Nodes with fewer than two neighbours were excluded from fitting. Channel gradients were summarized by row norms and the coupling matrix

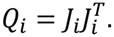

For edge transport, Jacobians were normalized by their Frobenius norms,

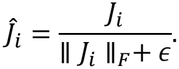

Fibre coordinates were clipped to [−5, 5]. The diagonal amplitude term for an oriented edge from u to v was

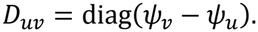

The antisymmetric channel-mixing term was

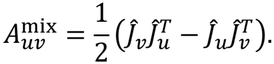

The edge generator was

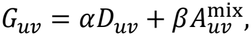

with α = β = 0.02. Generator norms were capped at the 98th percentile before exponentiation,

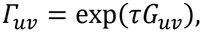

with *τ* = 0.05. Reverse transport was computed using the reversed fibre displacement and Jacobian order.

Holonomy was evaluated on graph triangles, retaining at most 40 triangles per node before deduplication. For a triangle (i, j, k),

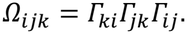

The loop residual was the holonomy minus the identity matrix; its Frobenius norm defined the triangle-level curvature magnitude.

Node curvature was averaged over incident triangles. Skew-holonomy structure and algebraic closure are detailed in Supplementary Methods S3.

### Field action and gauge consistency

The miRNA field action comprised covariant fibre mismatch, fixed scalar readout tension and triangular-loop curvature.

A fixed scalar biological readout was defined as

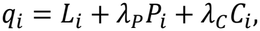

The readout coefficients were λP = 1.0 and λC = −2.0. Genes common to the oncogene and tumour-suppressor sets were excluded from both. The signed observable was the product of the readout and the gene-class label (+1 for oncogenes, −1 for tumour suppressors and 0 otherwise).

For each directed edge *u* → *v*, the local connection matrix *Γ*_*uv*_ transported the fibre state from node *u* to node *v*. The covariant residual was

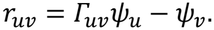

The covariant mismatch energy and fixed-readout tension were calculated as

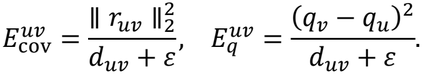

Here the denominator contains the edge length and a numerical regularizer of 10^−12^. Channel-specific covariant energies used the squared residual of each channel in the same expression. Edge energies were divided equally between endpoint genes.

For each triangle (*i, j, k*), the loop holonomy matrix *Ω*_*ijk*_ was compared with the identity matrix,

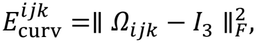

where ∥·∥_*F*_ denotes the Frobenius norm and *I*_3_ is the 3 × 3 identity matrix. Squared holonomy entries were summed across triangles for the full matrix and off-diagonal entries separately.

Global energies were obtained by summation over the corresponding edges or triangles. The combined action was

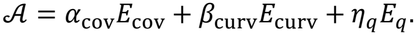

All three sector weights were set to one.

The connection-compatible action was the sum of covariant mismatch and curvature energies.

This action is invariant under local orthogonal fibre transformations. The observable energy uses a fixed biological readout vector.

Node energy was the sum of covariant mismatch and observable tension. Energy concentration was calculated as the fraction of total node energy in the top 1%, 5%, 10% and 20% of genes. We calculated correlations between node energy, the scalar observable *q* and node curvature.

Gauge consistency was evaluated under local orthogonal fibre transformations, with the fixed biological readout held constant (Supplementary Methods S3).

### Cellular cancerization field

The cancerization field was constructed on the same 11,990-gene manifold. Modality-specific transitions were calculated as tumour minus NAT group means for RNA, protein, methylation, miRNA and transcription-factor data.

The miRNA transition combined latent loading and protein-linked repression positively and RNA–protein decoupling negatively,

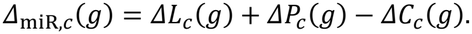

The transcription-factor transition, Δ_TF,*c*_(*g*), was computed in the same NAT-to-tumour direction from the TF signed-pressure field. Methylation was used as an accessibility gate for regulatory action.

If 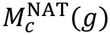 and 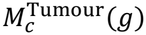 denote the mean methylation levels in NAT and tumour, respectively, the gate was

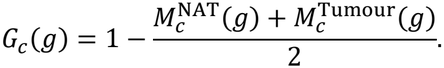

The total regulatory transition was

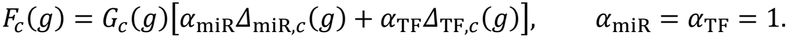

Cell-state displacement was defined separately from RNA, protein and methylation, with negative orientation for methylation,

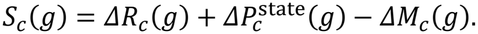

This state displacement provided an external functional readout for the regulatory field. The seven-channel representation was

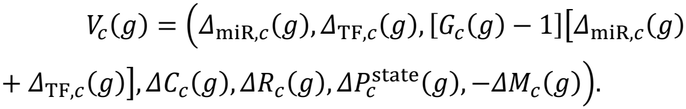

The methylation-gate contribution and RNA–protein decoupling were retained separately in the seven-channel representation.

A local channel frame was estimated for each gene from the standardized seven-channel vectors in its neighbourhood on the gene base. Neighbourhoods were defined by a *k*-nearest-neighbour graph on the base manifold with *k* = 10, and a rank-two local frame was retained. Let *Q*_*i*_ denote the orthonormal channel frame at gene *i*. For an edge *i*–*j*, the transport from the frame at *j* to the frame at *i* was obtained by orthogonal Procrustes alignment. With

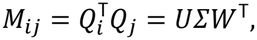

the edge transport was

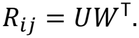

If 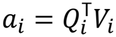 and 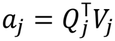 are the local frame coordinates of neighbouring genes, the covariant mismatch was

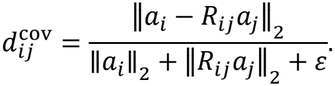

Ordinary mismatch was computed as the Euclidean distance between row-normalized channel vectors. The overlap between adjacent local subspaces was summarized from the singular values of 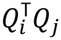. Curvature was measured from the failure of frame transport to close around triangular loops of the base graph. For a triangle *i*–*j*–*k*,

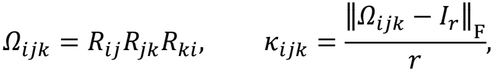

where *r* = 2 is the local-frame rank. As controls, all connection summaries were recomputed after random global rotations of the channel basis and after shuffling gene positions relative to the field on the base manifold.

Sensitivity to the shared miRNA input was assessed by removing the miRNA transition channel and repeating the geometric analysis (Supplementary Methods S4).

### Graph-field dynamics and emergence

#### Graph-field formulation

Relaxational dynamics were analysed on the gene base graph, with genes as nodes and local neighbourhood relations as edges. Each gene carried a continuous process-specific polarity variable in [−1, 1].

Positive, negative and near-zero polarities were interpreted according to the biological input field. Dynamics were initialized from small random perturbations around zero or a process-specific signed transition field. Final states were discretized into positive, negative and neutral basins using process-specific thresholds. Mesoscopic domains and phase separation were calculated from these labels.

#### miRNA regulatory dynamics

For miRNA-derived inhibitory regulation, the node polarity *m*_*i*_ represented the direction of the miRNA-induced regulatory state on the gene manifold. Positive values denoted anti-tumour-oriented states, negative values denoted pro-tumour-oriented states and values near zero denoted intermediate states.

The effective free-energy functional was

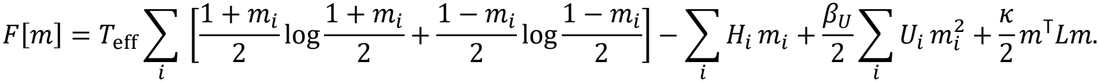

Here *L* is the graph Laplacian, *U*_*i*_ is a node-specific local barrier, *H*_*i*_ is the miRNA-derived directional drive, *T*_eff_ is an effective temperature-like regularization parameter, *β*_*U*_ controls the barrier strength and *κ* controls graph smoothness. The directional drive was defined from the three miRNA fibre-state components,

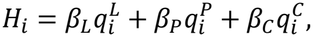

where 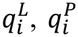 and 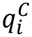 denote the latent-loading, protein-state and RNA-protein decoupling components, respectively. These inputs were standardized and smoothed over the graph neighbourhood before entering the dynamics. The local barrier *U*_*i*_ was derived from the node covariant-mismatch energy, z-score standardized, graph-smoothed and min-max rescaled.

The continuous dynamics were

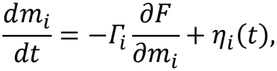

where *Γ*_*i*_ is a node-specific relaxation rate and *η*_*i*_(*t*) is a weak Gaussian perturbation. In the small-amplitude regime, the entropic term yields a Landau-like linear and cubic restoring force on *m*_*i*_ as a coarse-grained bounded polarity variable.

For each cancer type, mRNA, protein, miRNA expression, miRNA-target information and cancer-specific oncogene/tumour-suppressor annotations were aligned to the induced subgraph of the pan-cancer gene base. miRNA-target interactions were obtained from the miRDB-derived binding table.

Only genes shared by the expression matrices, graph topology and required annotations were retained. The graph Laplacian was calculated from the symmetrized adjacency matrix of the retained subgraph. Baseline parameters were βL = βP = βC = 1.0, βU = 0.8, κ = 0.7, Teff = 0.25 and Γ_0_ = 1.0.

Weak Gaussian noise with scale 0.01 was added during integration. Numerical integration was performed using an explicit forward relaxation scheme with time step *dt* = 0.02 for 12,000 steps. Simulations were initialized from small random perturbations around zero. After each update, node states were clipped to remain within [−1,1]. Energy, mean polarity and basin fractions were monitored during relaxation.

Final node states were classified as anti (polarity ≥ 0.18), pro (polarity ≤ −0.18) or middle (absolute polarity < 0.18).

#### Cancerization dynamics

Cancerization polarity was initialized from the signed cancer-specific regulatory transition,

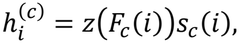

where *F*_*c*_(*i*) is the cancer-level regulatory transition field, *s*_*c*_(*i*) is the cancer-specific oncogene/tumour-suppressor sign, with + 1 for oncogenes, −1 for tumour suppressors and 0 otherwise, and *z*(·) denotes robust z-scoring. An independent state-functional score used for consolidation analysis was defined analogously as

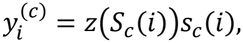

where *S*_*c*_(*i*) denotes the state-functional gene score for cancer type *c*.

Cancerization polarity was evolved on the row-normalized base-manifold adjacency matrix *W*. The relaxation was implemented as an anchored neighbour-coupled map,

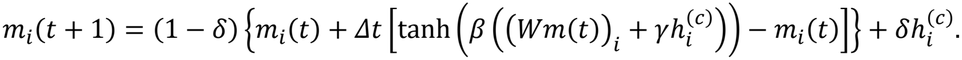

The neighbourhood average Wm, initial transition polarity and current polarity determined the relaxation update. Parameters were Δt = 0.45, β = 1.15, γ = 0.65 and δ = 0.02.

Relaxation was run for 120 steps. Trajectories were summarized by mean polarity, mean squared polarity, mean absolute polarity and basin fractions. Final polarities ≥ 0.10 were positive, those ≤ −0.10 were negative, and the remainder were neutral.

#### Mesoscopic organization

For miRNA-derived dynamics, the retained subgraph of each cancer type was partitioned by greedy modularity optimization. Communities with fewer than 20 genes were excluded. For each retained community, we computed the fractions of anti, middle and pro nodes, the mean final polarity, the mean anti-oriented drive score and the community size. Communities were ordered by mean polarity to reconstruct the mesoscopic progression from anti-enriched to pro-enriched modules.

For cancerization dynamics, connected graph domains were extracted by requiring both graph connectivity and the same non-neutral polarity sign. Domains containing fewer than 20 genes were excluded. For each retained domain, we computed the domain size, fractional graph coverage, mean initial polarity, mean relaxed polarity, mean state-functional score and the correlation between relaxed polarity and the independent state-functional score.

#### Statistical validation of mesoscopic and collective organization

Phase-like separation was quantified using graph-edge, connected-domain and community-level summaries. At the edge level, only edges joining labelled non-neutral nodes were considered. The spin-like edge correlation was

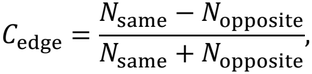

where *N*_same_ and *N*_opposite_ denote the numbers of same-sign and opposite-sign labelled edges, respectively. At the domain level, the dominant-cluster fraction was defined as the size of the largest connected component within a sign class divided by the total number of nodes in that sign class. At the community level, we computed weighted positive and negative occupancies, their absolute difference as an occupancy-imbalance metric, and a bimodality proxy from the distribution of community positive-state scores.

For miRNA-derived dynamics, permutation nulls were generated by random relabelling of anti, pro and middle states while preserving the observed label counts on the same graph. For each permutation, connected components, edge-level statistics and community-level occupancy summaries were recomputed. Empirical *P* values were obtained by comparing the observed edge correlation, dominant-cluster fraction, occupancy imbalance and community bimodality with their corresponding null distributions.

To further assess the origin and collective properties of mesoscopic organization, relaxation was repeated after removing graph coupling or permuting regulatory inputs and associated mobility within annotation and degree strata. Identity independence and combinatorial equivalence were examined using non-overlapping miRNA repertoires of increasing size with matched total regulatory loading. Structural and functional equivalence were identified when the shared signal exceeded identity-dependent variation and aligned positively with the full-repertoire readout across successive repertoire sizes. The same criterion was applied to perturbation responses.

For cancerization dynamics, null distributions were generated by shuffling the initial signed transition polarities across genes while keeping the graph topology fixed. Relaxation, domain extraction and domain-state alignment were then recomputed under the shuffled inputs. Observed domain condensation and state-functional alignment were compared with the null distributions.

Additional statistical tests, quantitative criteria for collective equivalence and parameter sensitivity analyses are described in Supplementary Methods S4.

### Latent effect-field geometry

#### Process representation

Each regulatory transition was represented by a process-specific gene-by-sample matrix, with each column giving the signed process state of one sample across genes.

The miRNA representation combined sample-level loading, protein-linked repression and RNA–protein decoupling,

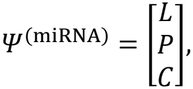

Gene features were standardized across stacked field-state observations without row-wise normalization.

For cell cancerization, the lifted representation was constructed from the cancer-specific regulatory transition field and the sample-level state displacement. For sample (s) belonging to cancer type (c), the lifted process value at gene (g) was

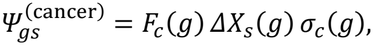

Here the factors are the cancer-level regulatory transition field, sample-level gene displacement and cancer-specific oncogene or tumour-suppressor sign, respectively. Genes with non-zero oncogene or tumour-suppressor annotation were retained, and each sample vector was L2-normalized.

Positive entries denote alignment with the annotated malignant regulatory direction.

#### Latent embedding

Latent coordinates were obtained by singular-value or principal-component decomposition,

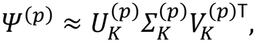

where K is the retained dimension. Sample coordinates were

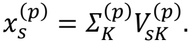

#### Axial–lateral decomposition

A directed process axis was defined in the latent sample space using two groups. For cancer and miRNA tumour-transition analyses, the reference and progressed groups were NAT and tumour samples. For ageing analyses, they were the corresponding reference and aged groups. Let 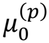 and 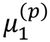 denote the centroids of the reference and progressed groups. The axial direction was

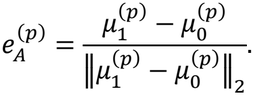

Sample displacements were measured relative to the reference centroid.

The axial coordinate was defined by projection onto 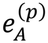,

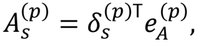

The orthogonal residual was

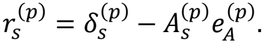

The lateral direction 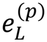 was defined as the first principal direction of the residual sample cloud, constrained to be orthogonal to 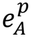. The lateral coordinate was

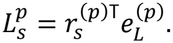

The lateral direction was oriented so that the progressed group had the larger mean signed lateral coordinate when both groups were available. Radial distance was the Euclidean distance from the reference centroid.

For descriptive comparisons across strata, axial, lateral and radial scores were min-max scaled after projection. All energy and phase analyses were performed on the unscaled projected coordinates unless stated otherwise.

#### Complex order parameter and energy allocation

The axial and lateral coordinates were combined into a complex process order parameter,

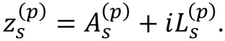

Process mass was defined as squared projected amplitude or, for lifted cancerization, the positive part of axial displacement.

Using the chosen non-negative mass 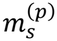, the mass-weighted axial and lateral energy fractions were

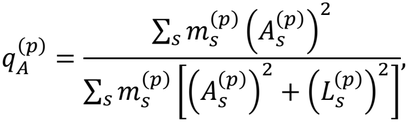

The lateral energy fraction was one minus the axial fraction.

Energy allocation was assessed by recomputing the mass-weighted fraction in bootstrap samples stratified by cancer, group or process.

The empirical GL-like bulk free-energy curve was defined from the bootstrap density of 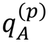,

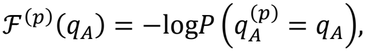

The curve was shifted to a minimum of zero.

#### Cross-scale geometry and Coxeter comparison

Cross-scale geometry was compared through local angular distributions and covariance-mode spectra, followed by a fixed comparison with candidate Coxeter source grammars.

#### Biological angles and spectra

Local directions extracted from each biological system were treated as unoriented lines. For unit-normalized local directions *v*_*i*_ and *v*_*j*_, the angular grammar was summarized by the absolute inner product

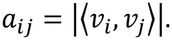

The resulting empirical distribution of *a*_*i*_*j* was used as the biological local-angle distribution. Covariance eigenvalues were normalized to unit sum over retained modes.

The shared target was the mean of the two normalized spectra over matched leading modes.

#### Coxeter reference grammars

H_4_ reference objects included simple roots, unoriented root lines, fundamental-weight orbits and generic group orbits. Simple roots were constructed from the Coxeter Gram matrix,

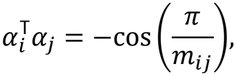

where *m*_*i*_*j* is the Coxeter edge label. For the H4 root-line grammar, the 120 H4 roots were collapsed into 60 unoriented root lines. Their absolute inner-product shell values were

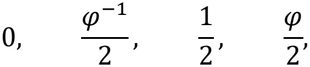

where

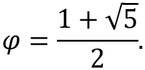

Pairwise absolute inner products were compared with biological angles using histogram similarity, Jensen–Shannon distance, Wasserstein distance, CDF-RMSE and nearest-shell assignment.

Candidate reference grammars comprised A4, D4, F4, H3, H4, E8, Random4 and Random8. All references were evaluated using the same shell–action score. Angular-envelope correspondence, spectral reconstruction and higher-order structural properties were examined separately.

#### Coxeter comparison and random-reference test

A fixed transposition map compared reference shell structure with biological pair-shell allocation and reference action structure with the angular-coupling spectra of the two fields.

For normalized distributions *p* and *q*, the component discrepancy used in the exchangeability analysis was

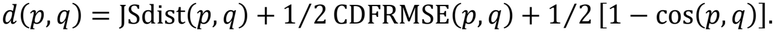

For each source grammar, the shell–action score was defined as

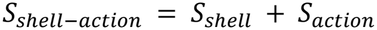

where lower values indicated greater compatibility with the shared biological geometry. Orbit-envelope and eigenmode-multiplicity measures were evaluated separately as secondary diagnostics. Source-level scores were calculated from the shared mean of the two biological fields.

Statistical support for H4 was assessed using a random-reference Monte Carlo test with 10,000 generated reference templates. Each reference comprised 5,000 isotropic directions in four dimensions, four ordered shell levels sampled from the unit interval with a minimum adjacent separation of 0.05, an 80-component rank-ordered action spectrum drawn from a Dirichlet(1) distribution, and an independently generated multiplicity profile. The biological inputs and scoring functions were held fixed throughout the comparison.

The random-reference test used a shared core discrepancy equal to the sum of shell, action and multiplicity discrepancies.

The one-sided empirical probability was calculated as

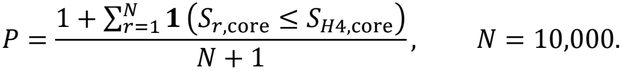

Detailed angular operators, spectral modulation and structural inheritance are described in Supplementary Methods S6.

### Physiological ageing and sEV recovery

#### Animal experiments and experimental design

Male C57BL/6J mice were obtained from GemPharmatech Co., Ltd. (Nanjing, China). All animal procedures were approved by the Institutional Animal Care and Use Committee of Nanjing University (IACUC-2010001). The intervention experiment comprised three groups: 3-month-old young controls, 22-month-old aged controls and 22-month-old aged mice treated with sEVs. Each group contained three mice. Aged mice were 22 months old at the start of treatment. Aged mice were allocated to vehicle or sEV treatment, and young control mice received vehicle on the same schedule. sEVs were prepared from 8-week-old male C57BL/6J donor mice. Donor mice were separate from the nine animals used for the sequencing experiment. All mice used in this study were male.

#### Isolation and characterization of plasma-derived sEVs

Blood collection, plasma preparation, and sEV isolation, resuspension and storage followed our published protocol, as well as characterization of plasma-derived sEV ^6^.

#### sEV administration and tissue collection

The sEV dose and administration schedule followed the short-term protocol reported previously^6^. For each injection, aged mice received 200 µl of sEV suspension in PBS via the tail vein. The suspension contained 1.80 µg total protein per µl, corresponding to 360 µg total protein per mouse per injection. Seven injections were administered over 2 weeks. Young and aged control mice each received 200 µl PBS per injection on the same schedule.

Animals were collected 4 days after the final injection. Mice were anaesthetized with 3–5% isoflurane in an induction chamber (oxygen flow, 1 l min^−1^) and maintained at 1.5–2.5% via a face mask. After deep anaesthesia was confirmed by the absence of a pedal withdrawal reflex, mice were perfused with pre-cooled sterile PBS through the left ventricle while the heart was still beating, with the right atrial appendage opened for outflow. Perfusion continued until the liver blanched and the effluent cleared. Mice were then euthanized by cervical dislocation without recovery from anaesthesia. Epididymal adipose tissue, hippocampus and liver were rapidly collected and processed fresh for single-nucleus RNA sequencing.

Single-nucleus RNA sequencing was performed on one experimental cohort of nine mice (three mice per group). For each tissue and condition, tissues from the three mice were pooled before library preparation, yielding one pooled sequencing sample. Nuclear profiles were subsequently aggregated into metacells for geometric analysis. Metacells represent subsamples of these pools and do not constitute independent animal replicates.

#### Nuclei isolation and single-nucleus RNA-seq library preparation

Single nuclei were isolated from freshly collected adipose tissue, hippocampus and liver using the GEXSCOPE Single Nucleus workflow (Singleron Biotechnologies, Nanjing, China). Tissue samples of up to approximately 100 mg were washed twice in ice-cold PBSE consisting of PBS supplemented with 2 mM EGTA. Samples were transferred to pre-cooled tubes and finely minced on ice in 50 µl Nucleus Separation Solution supplemented with RNase inhibitor and DTT, at final concentrations of 0.2 U µl^−1^ and 0.1 mM, respectively. A further 950 µl of supplemented Nucleus Separation Solution was added, and samples were incubated on ice for 5 min; hippocampal samples were incubated for 10 min. Suspensions were gently inverted at approximately 2-min intervals during incubation.

Tissue suspensions were passed through a 40-µm cell strainer and the filter was washed with 9 ml ice-cold PBSE. The filtrate was centrifuged at 200g for 2 min at 4 °C, after which 9 ml of the supernatant was transferred and centrifuged at 500g for 5 min at 4 °C to recover nuclei. Nuclear pellets were gently resuspended in pre-cooled PBS containing RNase inhibitor and DTT. Nuclei were stained with DAPI (1:1,000) for 2 min on ice in the dark and inspected by fluorescence microscopy for nuclear integrity, abundance and residual debris. Where required, suspensions were passed through a second 40-µm filter before library preparation.

Single-nucleus transcriptomic libraries were generated using the GEXSCOPE Single Nucleus RNA Library Kit for Matrix V2 and the Singleron Matrix automated single-cell library construction system (Singleron Biotechnologies). The concentration of the single-nucleus suspension was adjusted to 3–4 × 10^5^ nuclei ml^−1^ in PBS before loading onto the SCOPE microfluidic chip. Isolated nuclei and uniquely barcoded beads were distributed into microfluidic wells, where polyadenylated transcripts were captured on bead-bound oligonucleotides containing nucleus-specific cell barcodes and unique molecular identifiers (UMIs).

Following transcript capture, bead-bound mRNA was reverse-transcribed and the resulting cDNA was amplified. Amplified cDNA was purified using AMPure XP beads and assessed by fluorometric quantification and fragment analysis. Sequencing libraries were subsequently generated by cDNA fragmentation, adapter ligation, indexed PCR amplification and fragment-size selection according to the manufacturer’s GEXSCOPE protocol. Final libraries were subjected to fragment-size and concentration quality control before sequencing on an Illumina NovaSeq 6000 platform with 150-bp paired-end reads.

Raw sequencing reads were processed using CeleScope v1.5.2 (Singleron Biotechnologies) with default parameters. Cell barcodes and UMIs were extracted from R1 reads and corrected. Adapter sequences and poly(A) tails were removed from R2 reads, and the trimmed reads were aligned to the mouse GRCm38 (mm10) reference transcriptome using STAR v2.6.1b. Uniquely mapped reads were assigned to genes using featureCounts v2.0.1. Reads sharing the same cell barcode, UMI and gene assignment were grouped to generate nucleus-by-gene expression matrices for downstream tissue-specific quality control, cell-type annotation and metacell construction.

#### Single-cell data processing and metacell construction

Annotated single-nucleus expression matrices from liver, fat and hippocampus were stratified by tissue, condition (Young, Aged and Intervention), sample and cell type.

For each tissue, cells with fewer than 100 detected genes were excluded, genes detected in fewer than 10 cells were removed and cells with more than 25% mitochondrial counts were excluded when mitochondrial information was available. Expression values were library-size normalized to a target count of 10,000 and log-transformed unless the input matrix was already log-transformed. Gene symbols were matched to the AnnData feature names and all downstream tissue-geometry analyses were performed within each tissue separately.

To reduce single-cell sparsity and to keep cell-type composition explicit, the geometry was constructed from metacells rather than individual cells. Within each tissue, cells were grouped by condition, sample and annotated cell type. Groups containing fewer than 20 cells were excluded. For each retained group, cells were randomly partitioned into approximately equal chunks with a target size of 80 cells. The metacell expression value for gene *g* in metacell *s* was the mean expression across cells assigned to that metacell,

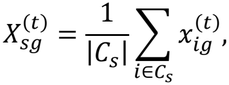

where *t* denotes tissue, *C*_*s*_ is the set of cells in metacell *s*, and 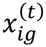 is the expression of gene *g* in cell *i*. Tissues with fewer than 15 metacells after this procedure were not analysed further.

#### Tissue-specific ageing and service gene sets

Ageing-burden genes comprised human senescence-inducing genes from CellAge mapped to mouse orthologues using the Mouse Genome Informatics protein-coding orthology report and mouse anti-longevity genes from GenAge. Tissue-service genes were derived from the mouse MSigDB C2 canonical pathway collection and SynGO annotations^41,47,48^. Service domains comprised adipokine output, lipid storage, insulin–glucose buffering and thermogenic adipocyte programmes in fat; synaptic transmission and plasticity in hippocampus; and plasma protein and lipoprotein secretion, nitrogen–glucose–amino-acid metabolism, bile and lipid transport, xenobiotic conjugation and hepatocyte identity in liver. Pathways were assigned by domain-specific keyword matching, excluding immune, inflammatory and cellular stress or maintenance programmes.

Within each domain *d*, gene specificity was quantified as

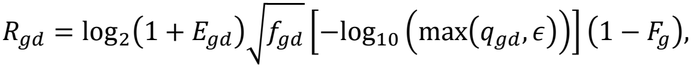

where *f*_*gd*_ and *F*_*g*_ are the fractions of domain-associated and all library terms containing gene *g*, respectively, *E*_*gd*_ = *f*_*gd*_/*F*_*g*_, *q*_*gd*_ is the Benjamini–Hochberg-adjusted one-sided Fisher exact-test P value for enrichment in domain-associated terms, and *ϵ* = 10^−12^. Genes with positive scores were retained and pooled across domains. All measured burden and service genes were retained irrespective of the sign of their ageing-associated expression change.

The tissue field included these module genes, the 2,500 genes with highest expression variance in young and aged nuclei, and the 1,500 genes with largest absolute differences between young and aged mean expression. The union was limited to 5,000 genes, retaining all module genes.

#### Ageing-burden and tissue-service orientation

Let ℛ denote the young and aged reference metacells. Gene expression was standardized using the mean and standard deviation estimated over ℛ, yielding standardized metacell vectors **x**_*i*_. For each tissue, burden and service directions were defined by centroid displacements within their respective gene subspaces:

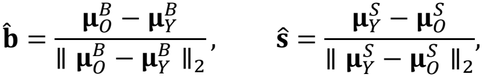

where 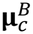 and 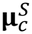 are the condition-specific centroids in the burden and service gene subspaces, and *Y* and *O* denote young and aged conditions. The corresponding scores were

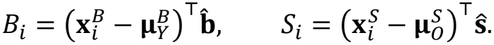

The ageing–service contrast was defined as

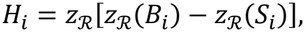

where *z*_ℛ_ denotes standardization using reference metacells. Higher scores represent movement along the ageing-associated burden direction and away from the young-associated service direction.

#### Tissue latent field and axial–lateral projection

Principal component analysis (PCA) of reference-standardized metacell expression was fitted to young and aged metacells, retaining up to eight components. Let **Z**_*i*_ denote the latent coordinates centred at the reference mean. The burden–service direction and overall ageing displacement were defined as

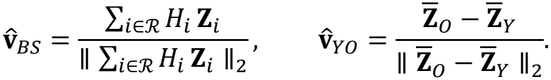

The ageing–service axis was the normalized equal-weight combination of these directions,

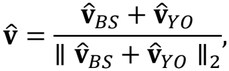

oriented towards the aged centroid. Axial position, orthogonal residual and lateral magnitude were given by

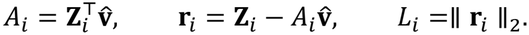

PCA of reference residuals yielded up to three lateral principal coordinates (LPC1–LPC3). All sEV-treated metacells were projected using the reference-fitted transformations. Axial and lateral energy fractions were

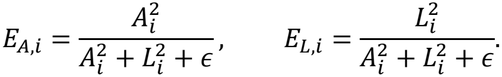

The reference allocations *ϕ*^−2^ and *ϕ*^−1^, where 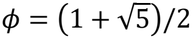, were used for descriptive comparison only.

#### Axial-lateral phase mapping

The first two residual lateral coordinates defined the polar phase. For metacell *s*,

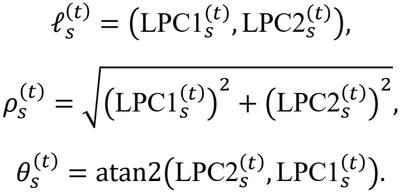

The phase angle was rotated, when possible, so that *θ* = 0 pointed along the Young-to-Aged lateral centroid displacement. Axial progression was divided into 12 sliding quantile windows with width 0.28. Windows containing fewer than 12 metacells were excluded. The lateral phase circle was divided into eight sectors, and axial-window by phase-sector cells containing fewer than three metacells were not used for module dominance summaries.

#### Pathway-theme annotation of lateral phase sectors

Biological modules were scored on the reconstructed metacell expression matrix and attached to the axial-phase map. Tissue-aware public sources were used for module annotation . Hippocampal modules were supported by SynGO and neural C2 terms, whereas fat and liver modules were drawn from tissue-filtered MSigDB C2 canonical pathway terms and optional GO biological-process terms. Large public pathway collections were compressed into pathway themes by clustering gene sets according to gene-overlap similarity. The default similarity measure was Jaccard similarity,

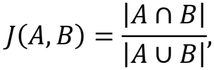

and public terms were clustered when their similarity exceeded the selected threshold. Clusters with fewer than two public terms were not retained for the compact public-theme analysis. Theme gene sets were formed from genes recurring across member terms, with minimum and maximum theme sizes imposed to avoid extremely small leaf annotations or overly broad generic programmes.

For each metacell *s* and pathway theme *h*, the module score was the mean expression of mapped theme genes,

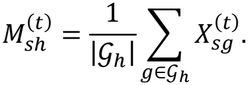

When required, module scores were residualized with respect to cell type before axial-phase summaries. Genes used to define the axial burden-service coordinate were removed from phase-annotation modules to reduce circularity between the axis definition and the biological interpretation of lateral sectors. For each tissue, the dominant module in each axial-window by phase-sector cell was defined as the module with the highest mean score among metacells in that cell. We also recorded condition occupancy in each axial-phase cell to distinguish geometry regions driven by Young, Aged or Intervention metacell composition.

## References

1 Regev, A. et al. The Human Cell Atlas. Elife 6 (2017). 10.7554/eLife.27041

2 Rozenblatt-Rosen, O. et al. The Human Tumor Atlas Network: Charting Tumor Transitions across Space and Time at Single-Cell Resolution. Cell 181, 236–249 (2020). 10.1016/j.cell.2020.03.053

3 Kitano, H. Systems biology: a brief overview. Science 295, 1662–1664 (2002). 10.1126/science.1069492

4 Barabasi, A. L. & Oltvai, Z. N. Network biology: understanding the cell’s functional organization. Nat Rev Genet 5, 101–113 (2004). 10.1038/nrg1272

5 Cohen, A. A. et al. A complex systems approach to aging biology. Nat Aging 2, 580–591 (2022). 10.1038/s43587-022-00252-6

6 Chen, X. et al. Small extracellular vesicles from young plasma reverse age-related functional declines by improving mitochondrial energy metabolism. Nat Aging 4, 814–838 (2024). 10.1038/s43587-024-00612-4

7 Khatri, P., Sirota, M. & Butte, A. J. Ten years of pathway analysis: current approaches and outstanding challenges. PLoS Comput Biol 8, e1002375 (2012). 10.1371/journal.pcbi.1002375

8 Subramanian, A. et al. Gene set enrichment analysis: a knowledge-based approach for interpreting genome-wide expression profiles. Proc Natl Acad Sci U S A 102, 15545–15550 (2005). 10.1073/pnas.0506580102

9 Coifman, R. R. & Lafon, S. Diffusion maps. Applied and Computational Harmonic Analysis 21, 5–30 (2006). 10.1016/j.acha.2006.04.006

10 Haghverdi, L., Buttner, M., Wolf, F. A., Buettner, F. & Theis, F. J. Diffusion pseudotime robustly reconstructs lineage branching. Nat Methods 13, 845–848 (2016). 10.1038/nmeth.3971

11 Saelens, W., Cannoodt, R., Todorov, H. & Saeys, Y. A comparison of single-cell trajectory inference methods. Nat Biotechnol 37, 547–554 (2019). 10.1038/s41587-019-0071-9

12 Ferrell, J. E., Jr. Bistability, bifurcations, and Waddington’s epigenetic landscape. Curr Biol 22, R458–466 (2012). 10.1016/j.cub.2012.03.045

13 Wang, J., Zhang, K., Xu, L. & Wang, E. Quantifying the Waddington landscape and biological paths for development and differentiation. Proc Natl Acad Sci U S A 108, 8257–8262 (2011). 10.1073/pnas.1017017108

14 Wang, J. Perspectives on the landscape and flux theory for describing emergent behaviors of the biological systems. J Biol Phys 48, 1–36 (2022). 10.1007/s10867-021-09586-5

15 Anderson, P. W. More is different. Science 177, 393–396 (1972). 10.1126/science.177.4047.393

16 Wilson, K. G. The renormalization group: Critical phenomena and the Kondo problem. Reviews of Modern Physics 47, 773–840 (1975). 10.1103/RevModPhys.47.773

17 Laughlin, R. B., Pines, D., Schmalian, J., Stojkovic, B. P. & Wolynes, P. The middle way. Proc Natl Acad Sci U S A 97, 32–37 (2000). 10.1073/pnas.97.1.32

18 Krakauer, D. C. et al. The challenges and scope of theoretical biology. J Theor Biol 276, 269–276 (2011). 10.1016/j.jtbi.2011.01.051

19 Dada, J. O. & Mendes, P. Multi-scale modelling and simulation in systems biology. Integr Biol (Camb) 3, 86–96 (2011). 10.1039/c0ib00075b

20 Vicsek, T. & Zafeiris, A. Collective motion. Physics Reports 517, 71–140 (2012). 10.1016/j.physrep.2012.03.004

21 Deutsch, A., Theraulaz, G. & Vicsek, T. Collective motion in biological systems. Interface Focus 2, 689–692 (2012). 10.1098/rsfs.2012.0048

22 Singer, A. & Wu, H. T. Vector Diffusion Maps and the Connection Laplacian. Commun Pure Appl Math 65 (2012). 10.1002/cpa.21395

23 Bartel, D. P. Metazoan MicroRNAs. Cell 173, 20–51 (2018). 10.1016/j.cell.2018.03.006

24 Ebert, M. S. & Sharp, P. A. Roles for microRNAs in conferring robustness to biological processes. Cell 149, 515–524 (2012). 10.1016/j.cell.2012.04.005

25 Hohenberg, P. C. & Halperin, B. I. Theory of dynamic critical phenomena. Reviews of Modern Physics 49, 435–479 (1977). 10.1103/RevModPhys.49.435

26 Vicsek, T., Czirok, A., Ben-Jacob, E., Cohen, I. I. & Shochet, O. Novel type of phase transition in a system of self-driven particles. Phys Rev Lett 75, 1226–1229 (1995). 10.1103/PhysRevLett.75.1226

27 Cross, M. C. & Hohenberg, P. C. Pattern formation outside of equilibrium. Reviews of Modern Physics 65, 851–1112 (1993). 10.1103/RevModPhys.65.851

28 Ferrell, J. E., Jr. Self-perpetuating states in signal transduction: positive feedback, double-negative feedback and bistability. Curr Opin Cell Biol 14, 140–148 (2002). 10.1016/s0955-0674(02)00314-9

29 Huang, S., Ernberg, I. & Kauffman, S. Cancer attractors: a systems view of tumors from a gene network dynamics and developmental perspective. Semin Cell Dev Biol 20, 869–876 (2009). 10.1016/j.semcdb.2009.07.003

30 Mojtahedi, M. et al. Cell Fate Decision as High-Dimensional Critical State Transition. PLoS Biol 14, e2000640 (2016). 10.1371/journal.pbio.2000640

31 Maslov, S. & Sneppen, K. Specificity and stability in topology of protein networks. Science 296, 910–913 (2002). 10.1126/science.1065103

32 Fortunato, S. Community detection in graphs. Physics Reports 486, 75–174 (2010). 10.1016/j.physrep.2009.11.002

33 Belkin, M. & Niyogi, P. Laplacian Eigenmaps for Dimensionality Reduction and Data Representation. Neural Computation 15, 1373–1396 (2003). 10.1162/089976603321780317

34 Trapnell, C. et al. The dynamics and regulators of cell fate decisions are revealed by pseudotemporal ordering of single cells. Nat Biotechnol 32, 381–386 (2014). 10.1038/nbt.2859

35 La Manno, G. et al. RNA velocity of single cells. Nature 560, 494–498 (2018). 10.1038/s41586-018-0414-6

36 Moris, N., Pina, C. & Arias, A. M. Transition states and cell fate decisions in epigenetic landscapes. Nat Rev Genet 17, 693–703 (2016). 10.1038/nrg.2016.98

37 Hanahan, D. Hallmarks of Cancer: New Dimensions. Cancer Discov 12, 31–46 (2022). 10.1158/2159-8290.CD-21-1059

38 Vogelstein, B. et al. Cancer genome landscapes. Science 339, 1546–1558 (2013). 10.1126/science.1235122

39 Kinker, G. S. et al. Pan-cancer single-cell RNA-seq identifies recurring programs of cellular heterogeneity. Nat Genet 52, 1208–1218 (2020). 10.1038/s41588-020-00726-6

40 Quintanal-Villalonga, A. et al. Lineage plasticity in cancer: a shared pathway of therapeutic resistance. Nat Rev Clin Oncol 17, 360–371 (2020). 10.1038/s41571-020-0340-z

41 Lopez-Otin, C., Blasco, M. A., Partridge, L., Serrano, M. & Kroemer, G. The hallmarks of aging. Cell 153, 1194–1217 (2013). 10.1016/j.cell.2013.05.039

42 Lopez-Otin, C., Blasco, M. A., Partridge, L., Serrano, M. & Kroemer, G. Hallmarks of aging: An expanding universe. Cell 186, 243–278 (2023). 10.1016/j.cell.2022.11.001

43 A single-cell transcriptomic atlas characterizes ageing tissues in the mouse. Nature 583, 590–595 (2020). 10.1038/s41586-020-2496-1

44 Schaum, N. et al. Ageing hallmarks exhibit organ-specific temporal signatures. Nature 583, 596–602 (2020). 10.1038/s41586-020-2499-y

45 Ocampo, A. et al. In Vivo Amelioration of Age-Associated Hallmarks by Partial Reprogramming. Cell 167, 1719–1733 e1712 (2016). 10.1016/j.cell.2016.11.052

46 Browder, K. C. et al. In vivo partial reprogramming alters age-associated molecular changes during physiological aging in mice. Nat Aging 2, 243–253 (2022). 10.1038/s43587-022-00183-2

47 Koopmans, F. SynGO: An Evidence-Based, Expert-Curated Knowledge Base for the Synapse. Neuron (2019). 10.1016/j.neuron.2019.05.002

48 Liberzon, A. Molecular signatures database (MSigDB) 3.0. Bioinformatics (2011). 10.1093/bioinformatics/btr260

