## Supplemental Table, Figures and Methods for "Effect-field geometry reveals a shared mathematical architecture for biological emergence across scales"

**Tables**

| Supplementary Table 1 \|  Public molecular datasets used in this study | | | |
| --- | --- | --- | --- |
| CANCER  tYPE | **Data modality** | **Data source** | **Dataset / project identifier** |
| BC | miRNA | TCGA, CPTAC | TCGA-BRCA, CPTAC-2, CPTAC-3 |
| BC | mRNA | TCGA | TCGA-BRCA |
| BC | Protein | CPTAC | CPTAC2 Breast Cancer Proteome |
| BC | DNA methylation | TCGA | TCGA-BRCA |
| CCRCC | miRNA | TCGA, CPTAC | TCGA-KIRC, CPTAC-3 |
| CCRCC | mRNA | TCGA | TCGA-KIRC |
| CCRCC | Protein | CPTAC | CPTAC3 Clear Cell Renal Cell Carcinoma Proteome |
| CCRCC | DNA methylation | TCGA | TCGA-KIRC |
| CRC | miRNA | GEO, CPTAC | GSE14985, GSE35982, GSE48267, GSE115114, GSE121842, CPTAC-2, CPTAC-3 |
| CRC | mRNA | TCGA | TCGA-COAD |
| CRC | Protein | CPTAC | CPTAC2 Prospective Colon PNNL Proteome (PDC000116) |
| CRC | DNA methylation | TCGA | TCGA-COAD |
| GBM | miRNA | TCGA, CPTAC | TCGA-GBM, CPTAC-3 |
| GBM | mRNA | TCGA | TCGA-GBM |
| GBM | Protein | CPTAC | CPTAC3 Glioblastoma Multiforme Proteome |
| GBM | DNA methylation | TCGA | TCGA-GBM |
| HNSCC | miRNA | TCGA, CPTAC | TCGA-HNSC, CPTAC-3 |
| HNSCC | mRNA | TCGA | TCGA-HNSC |
| HNSCC | Protein | CPTAC | CPTAC3 Head and Neck Carcinoma Proteome |
| HNSCC | DNA methylation | TCGA | TCGA-HNSC |
| NSCLC | miRNA | TCGA, CPTAC | TCGA-LUAD, TCGA-LUSC, CPTAC-3 |
| NSCLC | mRNA | TCGA | TCGA-LUAD, TCGA-LUSC |
| NSCLC | Protein | CPTAC | CPTAC3 Lung Adenocarcinoma and Lung Squamous Cell Carcinoma Proteomes |
| NSCLC | DNA methylation | TCGA | TCGA-LUAD, TCGA-LUSC |
| PDA | miRNA | TCGA, CPTAC | TCGA-PAAD, CPTAC-3 |
| PDA | mRNA | TCGA | TCGA-PAAD |
| PDA | Protein | CPTAC | CPTAC3 Pancreatic Ductal Adenocarcinoma Proteome |
| PDA | DNA methylation | TCGA | TCGA-PAAD |
| UCEC | miRNA | TCGA, CPTAC | TCGA-UCEC, CPTAC-3 |
| UCEC | mRNA | TCGA | TCGA-UCEC |
| UCEC | Protein | CPTAC | CPTAC3 Uterine Corpus Endometrial Carcinoma Proteome |
| UCEC | DNA methylation | TCGA | TCGA-UCEC |

**Supplementary Figures**

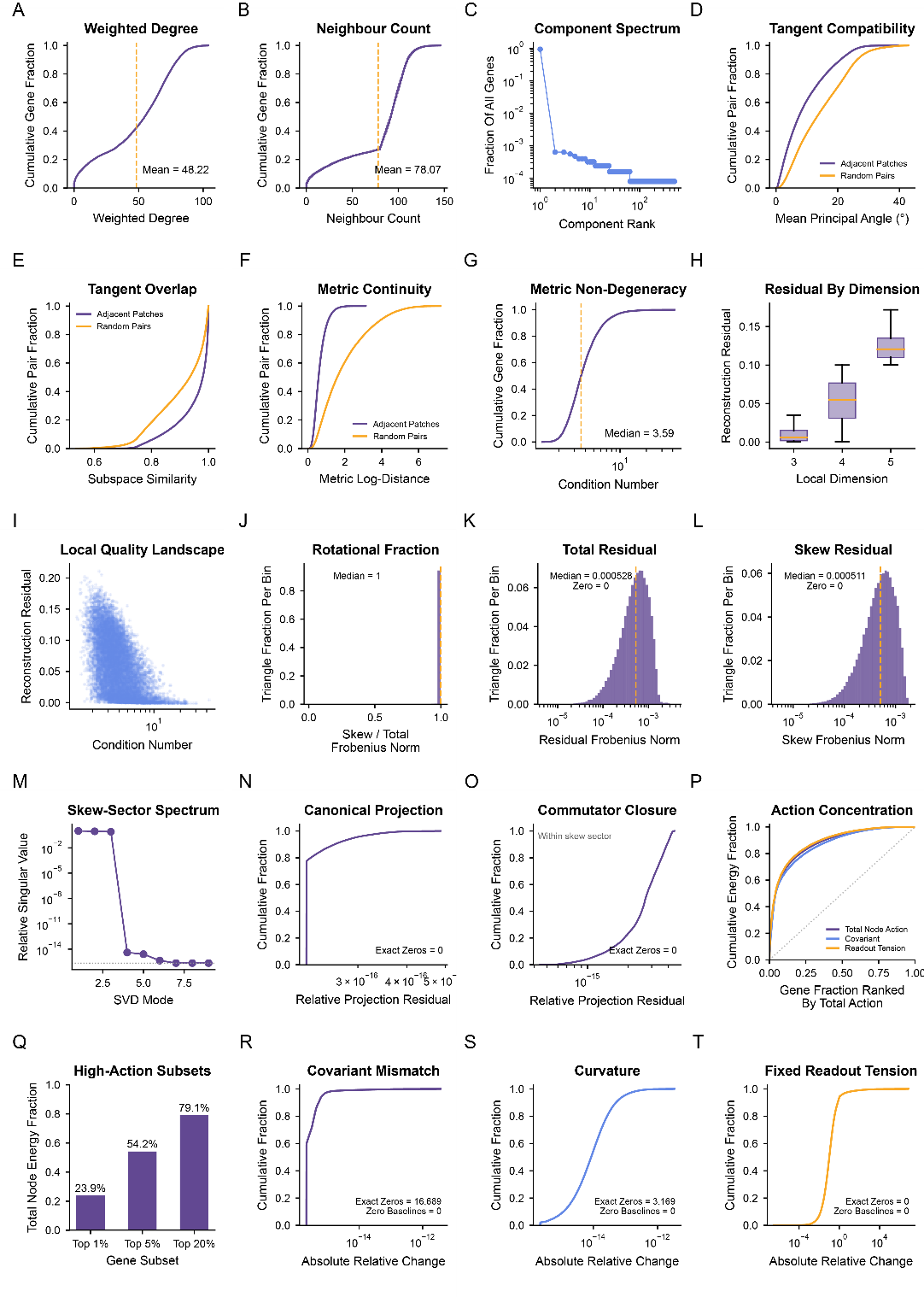

**Supplementary Fig. 1. Geometric, algebraic and invariance diagnostics of the pan-cancer miRNA field. (A)** Cumulative distribution of weighted gene degree on the selected base manifold; dashed line indicates the mean. **(B)** Cumulative distribution of local neighbour count. **(C)** Ranked connected-component spectrum, expressed as the fraction of all genes contained in each component. **(D)** Cumulative distributions of mean principal angles between adjacent tangent patches and randomly paired patches. **(E)** Tangent-subspace overlap for adjacent and random patch pairs. **(F)** Metric log-distance between adjacent and random patches, quantifying local metric continuity. **(G)** Distribution of local metric condition numbers; dashed line indicates the median. **(H)** Local reconstruction residual stratified by inferred intrinsic dimension. **(I)** Relationship between reconstruction residual and metric condition number across local patches. **(J)** Fraction of residual holonomy contained in the skew-symmetric sector across sampled triangular loops. **(K, L)** Distributions of total (K) and skew-symmetric (L) residual Frobenius norms; dashed lines indicate medians. **(M)** Singular-value spectrum of the skew sector, showing three resolved non-zero modes. **(N)** Relative residual after projection of skew holonomy onto the canonical L–P, L–C and P–C generators. **(O)** Relative residual of commutator closure within the same generator basis. **(P)** Cumulative concentration of total node action, covariant mismatch and fixed readout tension after ranking genes by total action. **(Q)** Fraction of total node energy captured by the top 1%, 5% and 20% of genes. **(R–T)** Sensitivity of covariant mismatch (**R**), curvature (**S**) and fixed readout tension (**T**) to orthogonal rotations of the fibre basis, shown as cumulative distributions of absolute relative change.

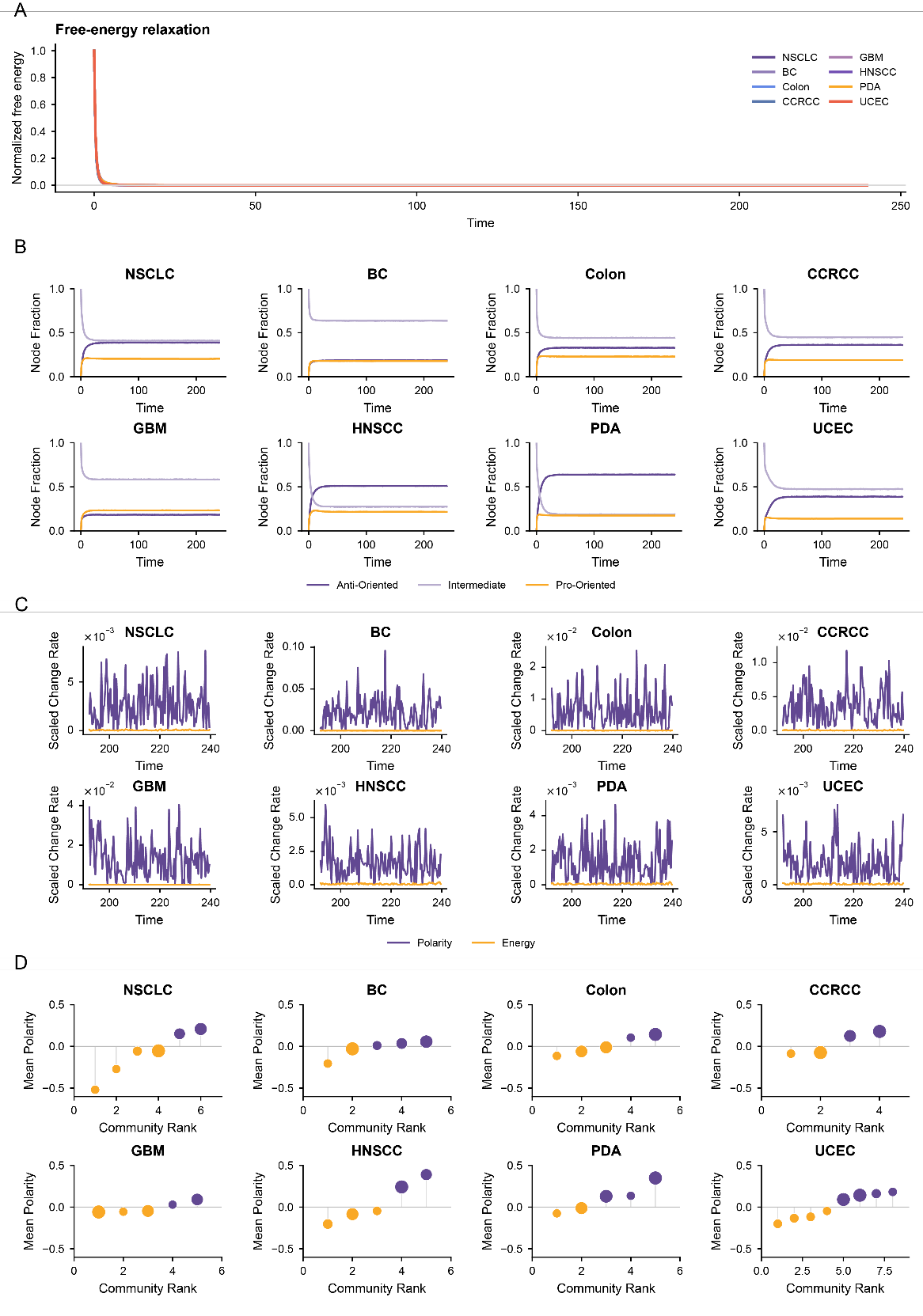

**Supplementary Fig. 2. Relaxation kinetics and mesoscopic condensation of the miRNA field. (A)** Normalized free energy during relaxation for the eight cancer-specific miRNA fields. **(B)** Temporal evolution of the fractions of anti-oriented, intermediate and pro-oriented nodes in each cancer. **(C)** Late-stage scaled rates of change in polarity and energy, showing stability of the relaxed states. **(D)** Mean polarity of ranked mesoscopic communities after relaxation for each cancer; colours distinguish anti- and pro-oriented communities.

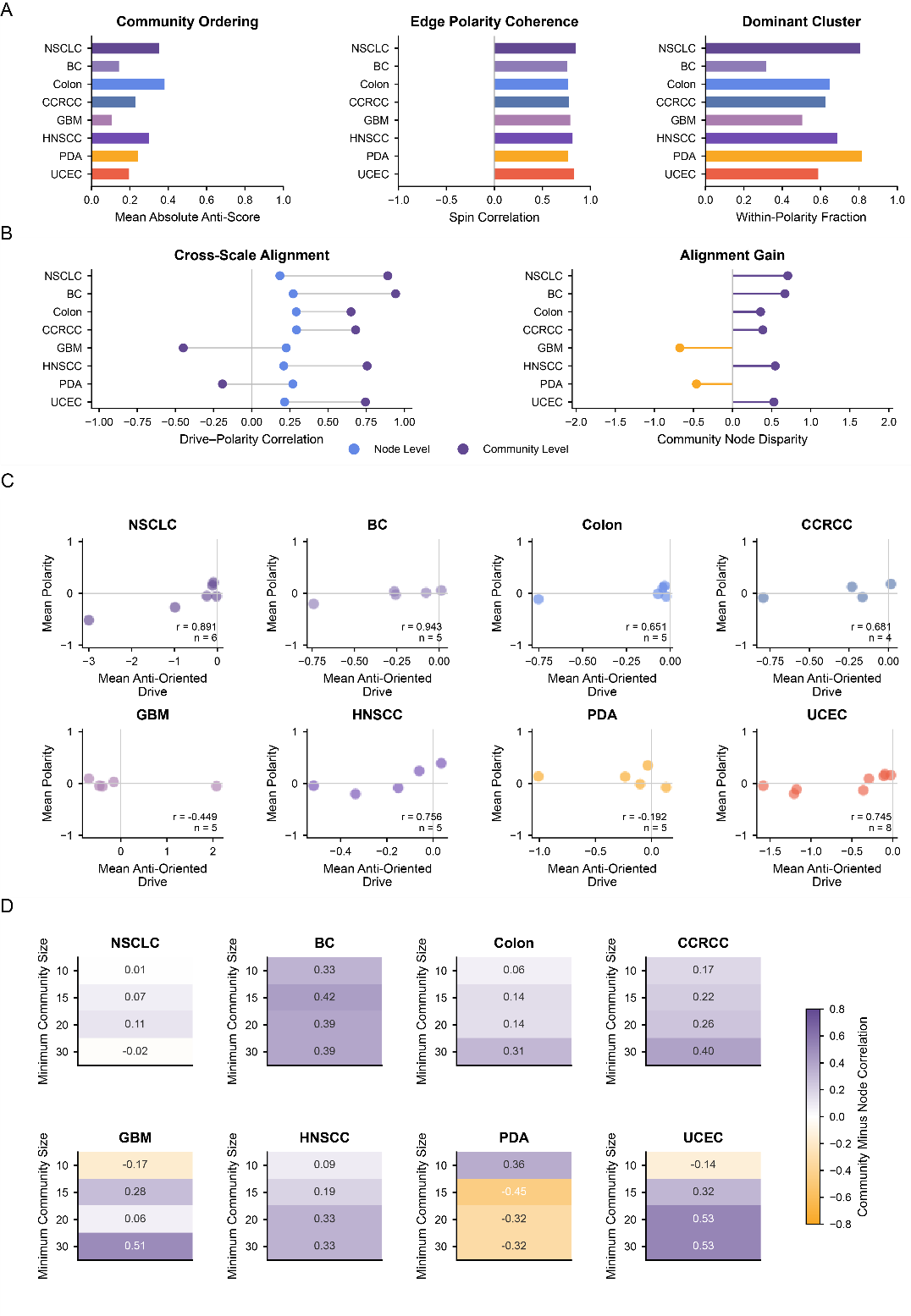

**Supplementary Fig. 3. Cross-scale functional alignment and robustness of mesoscopic emergence. (A)** Complementary measures of mesoscopic organization across cancers: community ordering, quantified by mean absolute anti-score; edge-polarity coherence, quantified by spin correlation; and dominant-cluster organization, quantified by the within-polarity fraction. **(B)** Left, cancer–functional alignment measured at node and community scales. Right, corresponding community-minus-node alignment gain; positive values indicate increased alignment after community aggregation. **(C)** Relationship between mean anti-oriented functional drive and mean relaxed polarity across retained communities for each cancer. Pearson correlation coefficients and numbers of retained communities are indicated. **(D)** Robustness of the community-minus-node alignment difference to the minimum community-size criterion. Numbers within cells indicate the alignment difference obtained at each threshold.

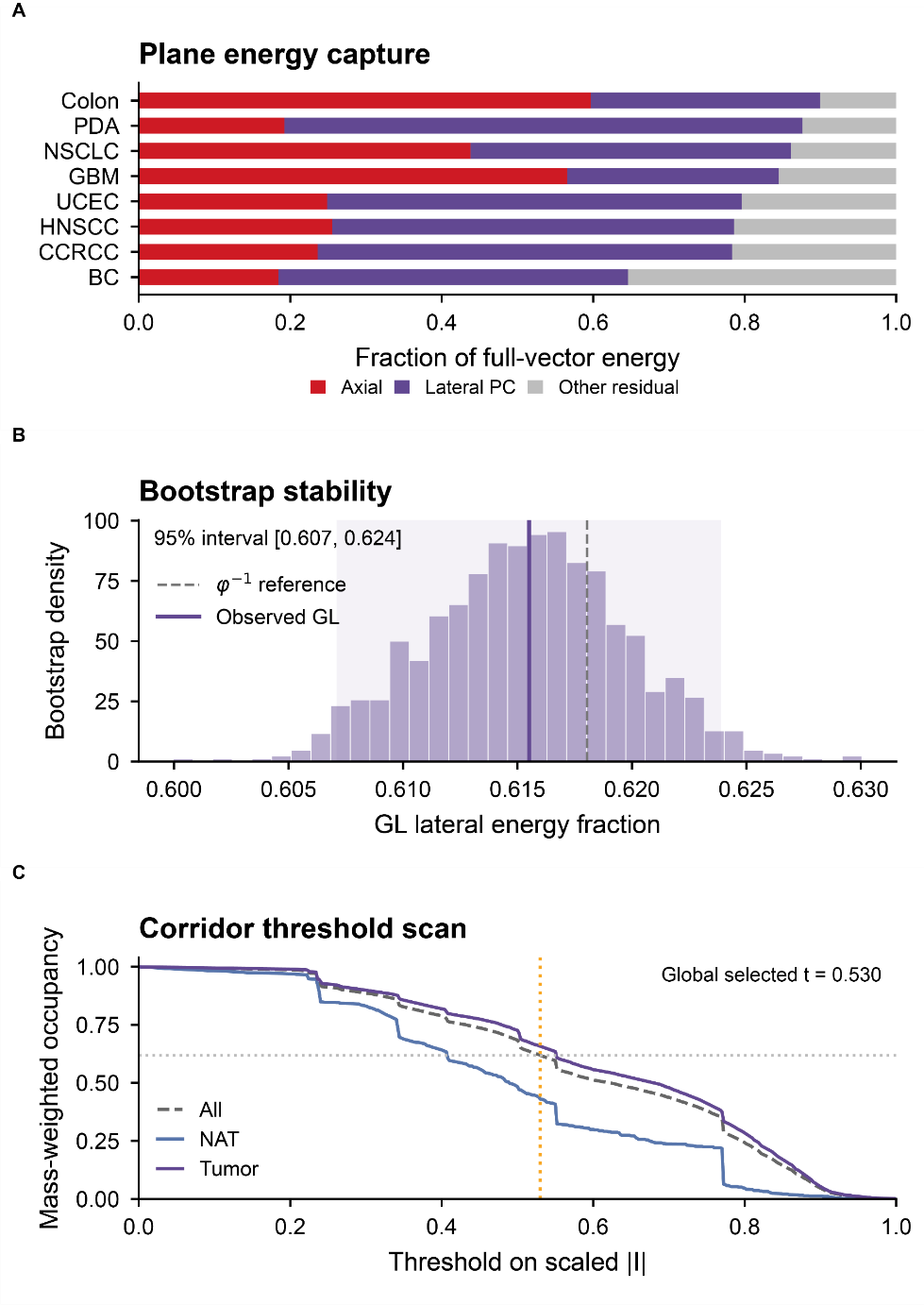

**Supplementary Fig. 4. Robustness of the axial–lateral representation and high-lateral corridor in the miRNA field. (A)** Fraction of full-vector field energy captured by the axial component, dominant lateral principal component and remaining residual dimensions for each cancer type. **(B)** Bootstrap distribution of the lateral energy fraction in the GL-like representation. The solid line denotes the observed value, the dashed line the $\phi^{-1}$ reference and the shaded region the indicated 95% bootstrap interval. **(C)** Threshold scan defining the high-lateral corridor. Curves show mass-weighted occupancy above increasing thresholds on scaled $\mathcal{\mid l\mid}$ for pooled, NAT and tumour states; the vertical dotted line marks the globally selected threshold.

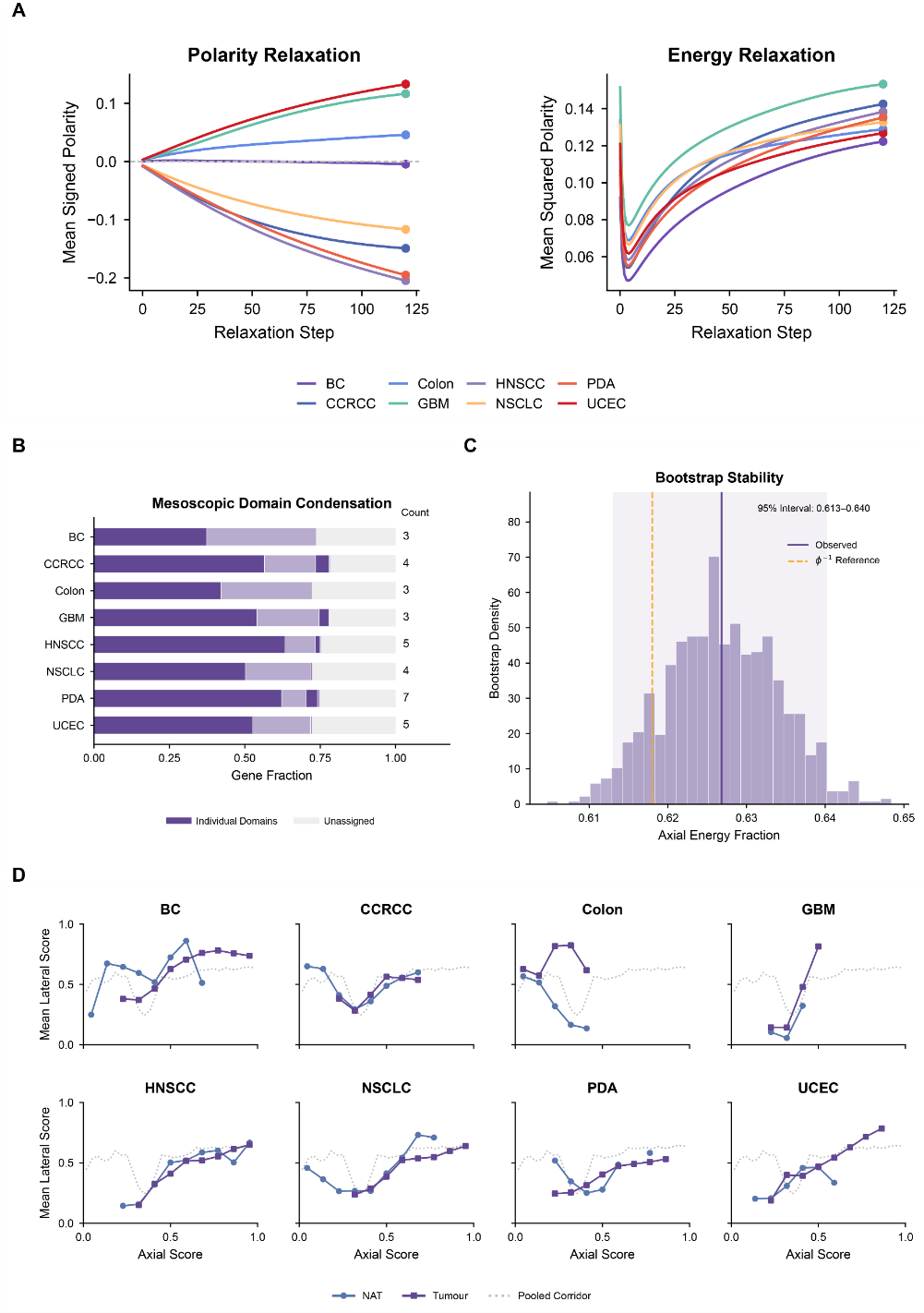

**Supplementary Fig. 5. Dynamical stability and shared reorganization of the cellular cancerization field. (A)** Relaxation of signed polarity (left) and mean squared polarity, used as the corresponding field-energy measure (right), across cancer types. **(B)** Mesoscopic domain condensation after relaxation. Stacked segments denote retained individual domains and the unassigned fraction; numbers indicate the number of retained domains. **(C)** Bootstrap distribution of the axial energy fraction. The solid line denotes the observed value, the dashed line the $\phi^{-1}$ reference and shading the indicated 95% interval. **(D)** Mean lateral score as a function of axial cancerization score for NAT and tumour states in each cancer. The dotted curve denotes the pooled reorganization corridor used as the shared reference.

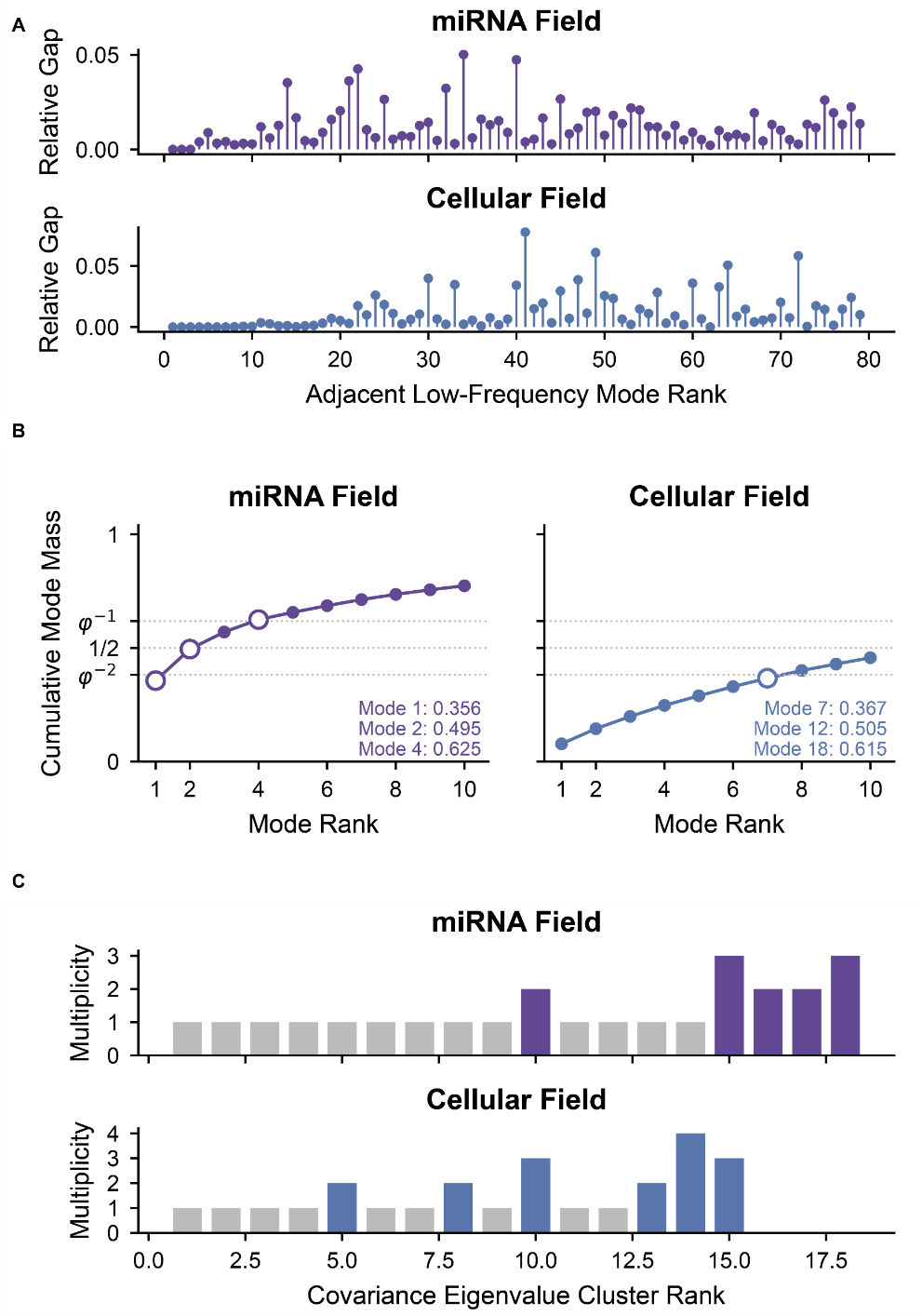

**Supplementary Fig. 6. Spectral landmarks and mode multiplicity in the shared molecular–cellular latent grammar. (A)** Relative gaps between adjacent low-frequency graph-diffusion modes in the miRNA and cellular fields. **(B)** Cumulative covariance-mode mass for the miRNA and cellular fields. Horizontal reference lines denote $\phi^{-2},\frac{1}{2}and \phi^{-1}$; open circles indicate the modes nearest to each reference, with the corresponding mode ranks and cumulative masses annotated. **(C)** Multiplicity of covariance-eigenvalue clusters in the two fields. Grey bars denote singleton clusters and coloured bars repeated eigenvalue clusters, highlighting multiplet structure in both representations.

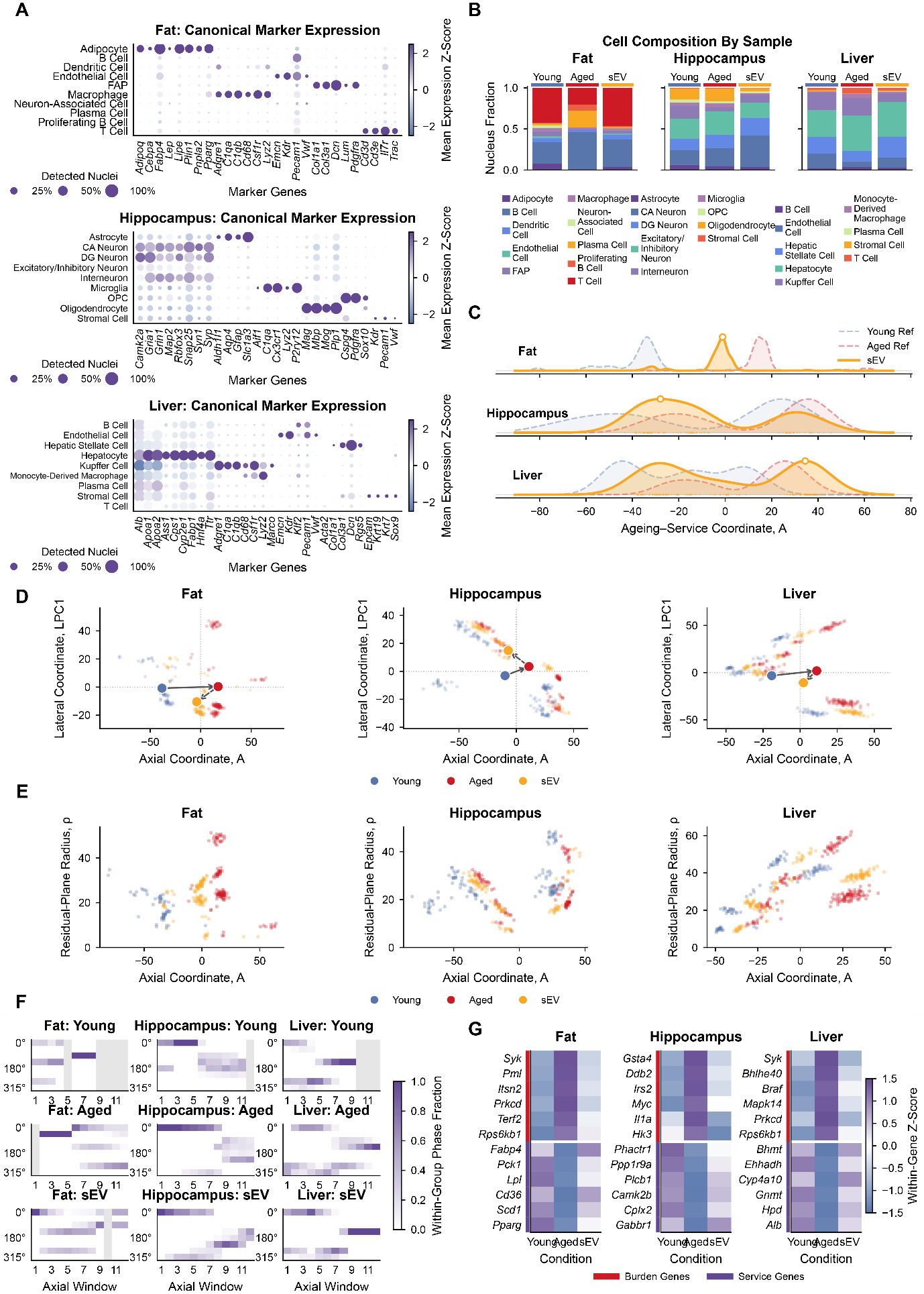

**Supplementary Fig. 7. Cellular composition, latent-state organization and gene-level recovery during physiological ageing and sEV treatment. (A)** Canonical marker expression used to annotate cell populations in fat, hippocampus and liver. Dot size denotes the fraction of nuclei in which each marker was detected and colour the mean within-cell-type expression z-score. **(B)** Cell-type composition of Young, Aged and sEV-treated samples in each tissue. **(C)** Distributions of the ageing–service axial coordinate. Dashed curves show Young and Aged reference distributions and the solid orange curve the sEV-treated distribution. **(D)** Tissue states projected onto the ageing–service axial coordinate and the first lateral principal component. Small points denote individual metacell states and large points condition centroids; arrows indicate displacement between condition centroids. **(E)** Residual-plane radius, $\rho$, as a function of axial coordinate for Young, Aged and sEV-treated states. **(F)** Within-condition phase occupancy across axial windows for each tissue and condition; colour denotes the fraction of states occupying each phase sector within an axial window. **(G)** Expression of representative ageing-burden and tissue-service genes across Young, Aged and sEV conditions. Values are within-gene z-scores; red and blue annotations denote burden and service genes, respectively.

### **Supplementary Methods**

#### **S1. Gene-manifold construction and local diagnostics**

The affinity threshold $\tau$ was scanned across the 0.20–0.99 quantiles of positive affinities. For each threshold, edges with $w_{ij}<\tau$ were removed. Candidate thresholds were required to retain a connected gene fraction of at least 0.85, a largest-connected-component fraction of at least 0.80 and a mean weighted degree of at least 3.0. Thresholds near the first graph-collapse point were excluded. Within the feasible region, the final threshold was selected by maximizing a balanced score,

$$S\left( \tau\right)=\tilde{G}\left( \tau\right)+\tilde{C}\left( \tau\right)+\tilde{\lambda}_{2}\left( \tau\right)+0.3\tilde{D}\left( \tau\right)-0.10\rho\left( \tau\right),$$

where $\tilde{G}$, $\tilde{C}$, $\tilde{\lambda}_{2}$ and $\tilde{D}$ are min-max-normalized largest-component fraction, connected gene fraction, second normalized-Laplacian eigenvalue and mean weighted degree, respectively, and $\rho$ is graph density. The highest-scoring feasible interior threshold was selected when the optimum lay at the scan boundary.

##### **Local geometric diagnostics of the base manifold**

Local geometry was evaluated on the largest connected component after spectral embedding.

Local neighbourhood structure was estimated in the standardized six-dimensional feature space. For each gene, we identified its 30 nearest neighbours and performed singular-value decomposition on the centred local neighbourhood matrix. Local intrinsic dimensionality was defined as the smallest number of singular-value components required to explain at least 90% of neighbourhood variance,

$$d_{i}=min\left\{ d:\frac{\sum_{k=1}^{d} s_{ik}^{2}}{\sum_{k} s_{ik}^{2}}\geq0.90 \right\},$$

where $s_{ik}$ denotes the $k$th singular value of the local neighbourhood around gene $i$. The diagnostic manifold dimension, $d_{M}$, was defined as the median of $d_{i}$ across genes. For each gene, local residual variance was computed as

$$r_{i}=1-\frac{\sum_{k=1}^{d_{M}} s_{ik}^{2}}{\sum_{k} s_{ik}^{2}}.$$

An inverse-variance metric proxy was constructed from the retained local singular values. With local eigenvalue $\lambda_{ik}=s_{ik}^{2}/\left( n_{i}-1 \right)$ for a neighbourhood of size $n_{i}$, the diagonal metric element was defined as

$$g_{ik}=\left( \lambda_{ik}+\epsilon\right)^{-1}, \epsilon={10}^{-8}.$$

The local condition number was computed as

$$\kappa_{i}=\frac{\max_{k}\lambda_{ik}}{\min_{k}\lambda_{ik}}.$$

Graph-neighbour pairs were compared with random gene pairs. For each graph-neighbour pair $\left( i,j \right)$, local tangent-subspace similarity was estimated from the singular values of $U_{i}^{T}U_{j}$, where $U_{i}$ and $U_{j}$ are the retained local basis matrices. Principal angles were computed as

$$\theta_{k}\left( i,j \right)=arccos s_{k}\left( U_{i}^{T}U_{j} \right),$$

where $s_{k}\left( \cdot\right)$ denotes the $k$th singular value. Local metric differences were evaluated using the Euclidean distance between log-transformed diagonal metric proxies, the relative difference between retained local eigenvalues and the difference in local condition number,

$$\Delta_{g}\left( i,j \right)=\left\| \log g_{i}-logg_{j} \right\|_{2},$$

$$\Delta_{\lambda}\left( i,j \right)=\frac{1}{d_{M}}\sum_{k=1}^{d_{M}} \frac{\left| \lambda_{ik}-\lambda_{jk} \right|}{0.5\left( \left| \lambda_{ik} \right|+\left| \lambda_{jk} \right| \right)+\epsilon}, \Delta_{\kappa}\left( i,j \right)=\left| \log\left( \kappa_{i}+\epsilon\right)-log\left( \kappa_{j}+\epsilon\right) \right|.$$

Random gene pairs of equal number were analysed in parallel to provide a background comparison. When the number of graph edges exceeded the diagnostic limit, a random subset of up to 50,000 unique graph-neighbour pairs was used.

#### **S2. Molecular data harmonization**

RNA and protein gene identifiers were harmonized by trimming whitespace and converting to uppercase. The first occurrence of each duplicate gene was retained, and non-finite expression values were replaced by zero. miRNA identifiers retained their original nomenclature after whitespace removal. Samples were indexed by cancer, modality, group and original sample identifier and analysed within each modality.

All fibre construction was restricted to genes present on the largest connected component of the base manifold. Global normalization anchors were defined separately for mRNA and protein by concatenating the corresponding matrices across cancers after reindexing to these genes. The global minimum and maximum were then used to place RNA and protein values on modality-specific 0-1 scales,

$$\tilde{X}=\frac{X-X_{\min}}{X_{\max}-X_{\min}+\epsilon},$$

with values clipped to the interval from 0 to 1. RNA and protein were normalized separately; miRNA expression retained its original scale.

For duplicated miRNA–gene pairs, the maximum binding score was retained. Interactions were restricted to measured miRNAs and genes on the largest connected component, and binding scores were min–max normalized across retained interactions.

The three raw fibre channels were z-score standardized across genes.

Zero standard deviations were replaced by one and non-finite standardized values by zero.

#### **S3. Skew holonomy and gauge consistency**

##### **Skew-holonomy basis and closure analysis**

Skew holonomy was evaluated using the first 100,000 retained triangles, or all triangles when fewer were available. For each triangle, the holonomy residual was centred relative to the identity,

$$H=\Omega-I_{3}.$$

The skew-symmetric component was then extracted,

$$H_{\mathrm{skew}}=\frac{1}{2}\left( H-H^{T} \right).$$

Total and skew residual norms and their ratio were calculated for each triangle. Each 3 × 3 skew residual was vectorized into nine entries, and the centred triangle-by-entry matrix was decomposed by singular-value decomposition. The first three right singular vectors defined the empirical 3 × 3 skew basis matrices. Mode occupancy was quantified by the singular values and explained variance.

Projection of a matrix M onto a candidate basis was quantified by a relative residual. Let B be the design matrix whose columns are the vectorized basis matrices, and let $v\left( M \right)$ denote the vectorized form of M. The least-squares coefficients were

$$c^{*}=arg\min_{c}\parallel v\left( M \right)-Bc\parallel_{2},$$

and the relative projection residual was

$$r\left( M;T_{k} \right)=\frac{\parallel v\left( M \right)-Bc^{*}\parallel_{2}}{\parallel v\left( M \right)\parallel_{2}+\epsilon}.$$

The corresponding projection fit was defined as one minus the residual.

Approximate closure of the empirical skew sector was tested using commutators. Using a fixed random seed, 10,000 pairs of triangle-level skew residuals were sampled with replacement. For each pair, the commutator was computed as

$$\left[ A,B \right]=AB-BA.$$

Each commutator was projected onto the empirical three-basis space defined by T1, T2 and T3. The closure score was defined as

$$closure=1-r\left( \left[ A,B \right];T_{1},T_{2},T_{3} \right).$$

The same projection was applied to commutators of the empirical basis matrices.

For coordinate reference, the empirical skew sector was also compared with the canonical three-dimensional skew basis corresponding to pairwise channel rotations in the L, P and C fibre coordinates,

$$E_{LP}=\left( \begin{matrix} 0 & -1 & 0 \\ 1 & 0 & 0 \\ 0 & 0 & 0 \end{matrix} \right), E_{LC}=\left( \begin{matrix} 0 & 0 & -1 \\ 0 & 0 & 0 \\ 1 & 0 & 0 \end{matrix} \right), E_{PC}=\left( \begin{matrix} 0 & 0 & 0 \\ 0 & 0 & -1 \\ 0 & 1 & 0 \end{matrix} \right).$$

The canonical skew basis provides coordinates for all real 3 × 3 skew-symmetric matrices.

##### **Local gauge transformation and gauge-consistency analysis**

Local basis transformations were applied to the z-scored $L$, $P$ and $C$ channel values using the empirical three-generator basis. The basis matrices were skew-symmetrized,

$$T_{k}\leftarrow1/2\left( T_{k}-T_{k}^{\mathsf{T}} \right),$$

The exponentials of these matrices defined orthogonal local rotations.

For each gene $i$, a coefficient vector $\boldsymbol{\theta}_{i}$ was sampled from a zero-mean normal distribution with standard deviation $\theta_{\mathrm{std}}=1.0$. A local generator was then constructed as

$$A_{i}=\sum_{k} \theta_{ik}T_{k}.$$

The local gauge matrix was defined by the matrix exponential

$$S_{i}=exp\left( \varepsilon A_{i} \right),$$

The rotation scale was 0.05. Orthogonality was evaluated from the Frobenius norm of the difference between the rotation cross-product and the identity; determinants were also evaluated. The inverse was the transpose.

The fibre state at each gene was transformed as

$$\psi_{i}'=S_{i}^{-1}\psi_{i}.$$

After fibre transformation, the scalar observable was recomputed using the same fixed biological readout coefficients,

$$q_{i}'=L_{i}'+\lambda_{P}P_{i}'+\lambda_{C}C_{i}',$$

with $\lambda_{P}=1.0$ and $\lambda_{C}=-2.0$.

For each directed edge $u\to v$, the connection matrix was transformed according to the column-vector convention used for the covariant residual $r_{uv}=\Gamma_{uv}\psi_{u}-\psi_{v}$:

$$\Gamma_{uv}'=S_{v}^{-1}\Gamma_{uv}S_{u}.$$

The transformed covariant residual was then

$$r_{uv}'=\Gamma_{uv}'\psi_{u}'-\psi_{v}'.$$

Under this convention,

$$r_{uv}'=S_{v}^{-1}r_{uv},$$

Edge-level covariant energies were compared before and after transformation by ratios and relative differences. The numerical residual error was

$$\parallel r_{uv}'-S_{v}^{-1}r_{uv}\parallel_{2}$$

was also computed for each edge as a direct check of gauge consistency.

Triangle holonomies were transformed by basepoint conjugation. For a loop based at gene $i$, the transformed holonomy was

$$\Omega_{ijk}'=S_{i}^{-1}\Omega_{ijk}S_{i}.$$

Curvature energy was then recomputed as

$$E_{\mathrm{curv}}'=\sum_{\left( i,j,k \right)} \parallel\Omega_{ijk}'-I_{3}\parallel_{F}^{2}.$$

Gauge consistency was summarized by comparing pre- and post-transformation values for $E_{\mathrm{cov}}$, $E_{\mathrm{curv}}$, $E_{q}$, the total action $\mathcal{A}$ and the connection-compatible action $\mathcal{A}_{\mathrm{conn}}$. Gauge consistency was evaluated from ratios and relative differences in the covariant and curvature energies. The scalar observable sector was evaluated separately, because $q$ is a fixed biological readout of the $L$–$P$–$C$ channels.

#### **S4. Cancerization-field sensitivity and mesoscopic diagnostics**

Ordinary mismatch was computed as the Euclidean distance between row-normalized channel vectors. The overlap between adjacent local subspaces was summarized from the singular values of $Q_{i}^{\mathsf{T}}Q_{j}$. Curvature was measured from the failure of frame transport to close around triangular loops of the base graph. For a triangle $i$–$j$–$k$,

$$\Omega_{ijk}=R_{ij}R_{jk}R_{ki}, \kappa_{ijk}=\frac{\left\| \Omega_{ijk}-I_{r} \right\|_{F}}{r},$$

where $r=2$ is the local-frame rank. As controls, all connection summaries were recomputed after random global rotations of the channel basis and after shuffling gene positions relative to the field on the base manifold.

The cancerization field was reconstructed after removing the miRNA transition component and retaining TF regulation, methylation gating and RNA–protein–methylation state displacement. Full and ablated lifted-process representations were reconstructed using matched genes and samples, with the original sample-wise normalization applied to both. We compared their covariance spectra, paired local directions and angular distributions. Spectral concentration was quantified by the cumulative variance fraction of the leading four modes, and angular similarity was assessed using Jensen–Shannon divergence between angle distributions. The analysis included 5,397 matched genes and 7,036 samples.

##### **Phase-like separation and permutation nulls**

Phase-like separation was quantified using graph-edge, connected-domain and community-level summaries. At the edge level, only edges joining labelled non-neutral nodes were considered. The frequencies of same-label and opposite-label edges were used to compute a spin-like edge correlation statistic,

$$C_{\mathrm{edge}}=\frac{N_{\mathrm{same}}-N_{\mathrm{opposite}}}{N_{\mathrm{same}}+N_{\mathrm{opposite}}},$$

where $N_{\mathrm{same}}$ and $N_{\mathrm{opposite}}$ denote the numbers of same-sign and opposite-sign labelled edges, respectively. At the domain level, the dominant-cluster fraction was defined as the size of the largest connected component within a sign class divided by the total number of nodes in that sign class. At the community level, we computed weighted positive and negative occupancies, their absolute difference as an occupancy-imbalance metric, and a bimodality proxy from the distribution of community positive-state scores.

For miRNA-derived dynamics, permutation nulls were generated by random relabelling of anti, pro and middle states while preserving the observed label counts on the same graph. For each permutation, connected components, edge-level statistics and community-level occupancy summaries were recomputed. Empirical $P$ values were obtained by comparing the observed edge correlation, dominant-cluster fraction, occupancy imbalance and community bimodality with their corresponding null distributions.

For cancerization dynamics, null distributions were generated by shuffling the initial signed transition polarities across genes while keeping the graph topology fixed. Relaxation, domain extraction and domain-state alignment were then recomputed under the shuffled inputs. Domain condensation and state-functional alignment were compared with the null distributions.

Phase-like separation was summarized by a rule-based classification. Stronger support was assigned to high same-sign edge correlation, a large dominant connected domain, strong positive-negative occupancy imbalance and marked community bimodality, provided that these statistics exceeded their corresponding null expectations. Each cancer was classified as showing weak or no, moderate, or strong phase-like separation.

As an auxiliary structural diagnostic, observed dominant-domain fractions and weighted community occupancies were also compared with the reference values $\varphi^{-1}$ and $\varphi^{-2}$. These comparisons were descriptive and null-based summaries; the reference values were not imposed on the dynamics.

##### **Parameter scanning and robustness of miRNA-derived dynamics**

Robustness was evaluated over directional-drive multipliers of 0.6, 0.8, 1.0, 1.2, 1.4 and 1.6, and barrier strengths of 0.4, 0.6, 0.8, 1.0 and 1.2.

All other baseline parameters were held fixed. For each cancer type and each parameter pair, three independent simulations were run from random initial conditions. For each run, node-basin assignments, community-level mesoscopic order, phase-like separation metrics and structure-function coupling summaries were recomputed. Metrics were averaged across the three repeats at each parameter pair.

#### **S5. Latent phase geometry and lateral corridors**

For physiological ageing analyses, the same lifted-process form was used after replacing the malignant transition field by an ageing-associated transition field and replacing the NAT-to-tumour state contrast by the corresponding young-to-aged or reference-to-aged state displacement. In its general form, the ageing process matrix was

$$\Psi_{gs}^{\left( \mathrm{age} \right)}=F_{\mathrm{age}}\left( g \right) \Delta X_{s}^{\left( \mathrm{age} \right)}\left( g \right) \rho\left( g \right),$$

where $F_{age}\left( g \right)$ is the ageing-associated transition field, $X_{s}^{\left( age \right)}\left( g \right)$ is the sample-level displacement from the ageing reference state, and g is the process-specific sign or functional orientation used for the ageing readout.

##### **Lateral corridor analysis**

For processes in which a high-lateral state was analysed explicitly, the lateral coordinate was scaled to a common interval and a single global threshold t was applied. A sample was assigned to the lateral corridor when

$$L_{s,scaled}^{\left( p \right)}\geq t_{\phi}.$$

The same threshold was used across all process strata. For each group or cancer-by-group stratum, we computed the fraction of process mass inside the corridor, the fraction of samples inside the corridor, the mean and median lateral coordinate, and the axial and lateral energy fractions. Progressed-minus-reference shifts were computed within each matched stratum using the same global projection and the same corridor definition.

##### **Coarse-grained internal connection**

The complex order parameter was coarse-grained into state nodes using 14 axial bins, with optional stratification by biological group and cancer type. Nodes containing fewer than five samples were excluded. For each retained state $u$, the mass-weighted complex order parameter and its phase were defined as

$$\psi_{u}=\frac{\sum_{s\in u} m_{s}z_{s}}{\sum_{s\in u} m_{s}}, \theta_{u}=arg\left( \psi_{u} \right),$$

where $z_{s}$ denotes the complex sample state and $m_{s}$ its process mass. Each node was represented by three coordinates comprising the mass-weighted axial score, lateral score and axial energy fraction. An undirected state graph was constructed by symmetrizing six-nearest-neighbour connectivity in this coordinate space.

A phase-gradient vector $\boldsymbol{\beta}_{u}$ was fitted at each node by distance-weighted ridge regression:

$$\boldsymbol{\beta}_{u}=\underset{\boldsymbol{\beta}}{\mathrm{argmin}}\left[ \sum_{v\mathcal{\in N}\left( u \right)} w_{uv}\left( \mathrm{wrap}\left( \theta_{v}-\theta_{u} \right)-\boldsymbol{\beta}^{\mathsf{T}}\left( \mathbf{x}_{v}-\mathbf{x}_{u} \right) \right)^{2}+\lambda\parallel\boldsymbol{\beta}\parallel^{2} \right],$$

where $\mathbf{x}_{u}$ denotes the state coordinates, $w_{uv}=1/\left( \parallel\mathbf{x}_{v}-\mathbf{x}_{u}\parallel+\varepsilon\right)$ and $\lambda={10}^{-3}$. The smoothed edge connection was obtained by averaging the fitted gradients at adjacent nodes:

$$A_{uv}=wrap\left[ \frac{1}{2}\left( \boldsymbol{\beta}_{u}+\boldsymbol{\beta}_{v} \right)^{\mathsf{T}}\left( \mathbf{x}_{v}-\mathbf{x}_{u} \right) \right].$$

Here, $\mathrm{wrap}$ maps angles to the principal interval $(-\pi,\pi]$. The ordinary and smoothed covariant mismatches along each edge were evaluated as

$$E_{uv}^{\mathrm{ord}}=\left| \psi_{v}-\psi_{u} \right|^{2}, E_{uv}^{\mathrm{cov}}=\left| \psi_{v}-e^{iA_{uv}}\psi_{u} \right|^{2},$$

with relative reduction

$$R_{uv}=1-\frac{E_{uv}^{\mathrm{cov}}}{E_{uv}^{\mathrm{ord}}+\varepsilon}.$$

For each triangular loop $\left( u,v,w \right)$, internal curvature was calculated from the oriented sum of smoothed edge connections:

$$F_{uvw}=wrap\left( A_{uv}+A_{vw}+A_{wu} \right).$$

Curvature magnitude and energy were quantified as $\left| F_{uvw} \right|$ and $F_{uvw}^{2}$, respectively. For each binning strategy, we summarized the numbers of retained states, edges and triangular loops, together with the mean edgewise covariant reduction, curvature magnitude and curvature energy.

#### **S6. Angular operators and H₄ structural transposition**

##### **Spectral transposition of angular grammar**

For a source grammar with directions $r_{i}$, we constructed an angular operator

$$K_{ij}=f\left( \left| \left\langle r_{i},r_{j} \right\rangle\right| \right),$$

where f($\cdot$) denotes the angular kernel. The tested kernels included direct absolute-inner-product kernels, squared kernels and kernels emphasizing the H4 φ-shell levels. The eigenvalue spectrum of each angular operator was normalized as

$$\rho_{k}^{\left( G \right)}=\frac{\xi_{k}^{\left( G \right)}}{\sum_{j} \xi_{j}^{\left( G \right)}},$$

where G denotes the source grammar and $xi_{k}^{G}$ is the k-th eigenvalue of its angular operator. The normalized source spectrum $\rho^{G}$ was compared with the biological covariance spectrum $\lambda^{b}$ across the leading modes using cosine similarity, Jensen-Shannon divergence, Wasserstein distance and CDF-RMSE.

Cumulative covariance mass was compared with the inverse golden ratio and its square.

##### **H4 orbit-envelope generation and biological spectral modulation**

Synthetic high-dimensional systems were generated from the H4 full action orbit envelope. The H4 reflection group was generated from the simple reflections

$$S_{\alpha}=I-2\alpha\alpha^{\mathsf{T}},$$

where α is a unit simple root. Acting on a generic seed vector v_0 produced the H4 orbit envelope

$$\Omega_{H4}=\left\{ gv_{0}: g\in W\left( H4 \right) \right\},$$

where W(H4) denotes the H4 reflection group.

Each orbit point ω in Ω_H4 was lifted into a high-dimensional feature representation using H4 root and shell anchors. The feature lift combined root-proximity and shell-code components,

$$\Phi\left( \omega\right)=\left[ \exp\left( -\frac{\left( 1-\left| \left\langle\omega,r_{i} \right\rangle\right| \right)^{2}}{2\sigma^{2}} \right),exp\left( -\frac{\left( \left| \left\langle\omega,r_{i} \right\rangle\right|-\tau_{j} \right)^{2}}{2\eta^{2}} \right),\omega\right],$$

where $r_{i}$ denotes an H4 root direction and

$$\tau_{j}\in\left\{ 0,\frac{\varphi^{-1}}{2},\frac{1}{2},\frac{\varphi}{2} \right\}$$

denotes the H4 shell values.

The lifted feature matrix was decomposed by singular-value decomposition.

The singular-value spectrum was replaced by the target biological spectrum,

$$X_{\mathrm{syn}}^{\left( b \right)}=U_{K}\left( \Lambda_{K}^{\left( b \right)} \right)^{1/2},$$

The diagonal matrix contains the leading target biological eigenvalues.

The synthetic system retained the H4-derived left singular vectors and the biological mode-mass allocation. Local directions were extracted from each synthetic system using the same neighbourhood procedure as for the biological systems. Reconstruction quality was assessed by comparing synthetic and biological local-angle distributions and covariance spectra.

##### **Structure inheritance after modulation**

Root-shell inheritance was measured by the fraction of synthetic local-direction pairs whose absolute inner products fell within a fixed tolerance of the H4 shell values

$$0, \frac{\varphi^{-1}}{2}, \frac{1}{2}, \frac{\varphi}{2}.$$

Orbit-envelope inheritance was measured by comparing the synthetic local-angle distribution with both the biological target and the original H4 orbit envelope.

Chamber-sector inheritance was assessed by assigning source or synthetic points to sign-pattern sectors defined by the H4 simple-root hyperplanes. For point x, the sector label was defined by

$$\left( \mathrm{sign}\left( x^{\mathsf{T}}\alpha_{1} \right),sign\left( x^{\mathsf{T}}\alpha_{2} \right),sign\left( x^{\mathsf{T}}\alpha_{3} \right),sign\left( x^{\mathsf{T}}\alpha_{4} \right) \right).$$

We summarized the number of occupied sectors, sector entropy, effective sector number and distance to chamber walls.

Reflection-action inheritance was evaluated by fitting transition operators to the modulated system. For each simple reflection $S_{\alpha}$, source points were reflected in the H4 orbit envelope and mapped to their nearest source neighbours. The corresponding synthetic points were then used to fit a linear operator $A_{\alpha}$. Approximate action survival was quantified by the equivariance error

$$\epsilon_{\mathrm{eq}}=\frac{\left\| ZA_{\alpha}-Z_{\alpha} \right\|_{F}}{\left\| Z_{\alpha} \right\|_{F}},$$

and by the involution error

$$\epsilon_{\mathrm{inv}}=\frac{\left\| A_{\alpha}^{2}-I \right\|_{F}}{\left\| I \right\|_{F}}.$$

φ-spectral inheritance was evaluated by comparing cumulative synthetic and biological covariance mass with $\varphi^{-2}$ and $\varphi^{-1}$, and by testing whether eigenmode weights formed multiplet-like groupings.
